# Delayed changes in model-derived corticothalamic parameters after a 10-Hz tACS protocol in disorders of consciousness: an exploratory longitudinal neural field modelling study

**DOI:** 10.64898/2026.12.17.774779

**Authors:** Pablo Núñez, Beatrice P. De Koninck, Lín Cόngyŭ, Catherine Duclos, Olivia Gosseries, Stefanie Blain-Moraes, Steven Laureys, Louis De Beaumont, Prejaas K.B. Tewarie

**Affiliations:** CERVO Brain Research Centre, Université Laval, QC, Canada; Biomedical Engineering Group (GIB), University of Valladolid, Valladolid, Spain; Centro de Investigación Biomédica en Red de Bioingeniería, Biomateriales y Nanomedicina (CIBER-BBN), Instituto de Salud Carlos III, Madrid, Spain; Department of Psychology, Université de Montréal, Montreal, QC, H3C 3J7, Canada; Hôpital du Sacré-Coeur-de-Montréal, CIUSSS du Nord-de-l’Île-de-Montréal Research Center (CRHSCM), Montreal, Montreal, QC, H4J 1C5, Canada; Institut du Cerveau - Paris Brain Institute - ICM, Inserm, CNRS, Sorbonne Université, Paris, France; Department of Anesthesiology and Pain Medicine, Université de Montréal, Montreal, Canada; Coma Science Group, University of Liege, Liege, Belgium; Djavad Mowafaghian Centre for Brain Health, UBC Faculty of Medicine, Vancouver, Canada; International Consciousness Science Institute, Hangzhou Normal University/Hangzhou Institute of Medicine, Chinese Academy of Sciences, Hangzhou, China; Department of Surgery, Université de Montréal, Montreal, QC, H3C 3J7, Canada; School of Physics, University of Nottingham, Nottingham, United Kingdom

## Abstract

**Background:** Mechanistic markers of non invasive brain stimulation (NIBS)-induced change are lacking in disorders of consciousness (DoC). We combined longitudinal high-density EEG with a corticothalamic neural field model (NFM) to track loop-level parameters changes during and after a 5-day, 10-Hz transcranial alternating current stimulation (tACS) protocol in patients with severe brain injury.

**Methods:** Longitudinal resting-state EEG recordings were combined with a biophysical corticothalamic neural field model in 11 patients with acute DoC who underwent a 5-day, 10-Hz tACS protocol (active n = 6, sham n = 5). EEG was recorded before and after each tACS session, and 24 hours and 7 days after the protocol.

**Results:** One week post-protocol, large between-group effect sizes were observed for the corticothalamic (*S_CT_*) and intrathalamic (*S_IT_*) loop gains, while no between-group difference was detected during the five stimulation days. The synaptic decay rate *α* increased in both groups and was positively associated with within-participant CRS-R total scores after adjustment for session, with arousal the only subscale with a significant association.

**Conclusion:** Though exploratory, these results indicate that loop-level corticothalamic parameters can be tracked longitudinally after acute severe brain injury, that larger between-group contrasts after tACS may be observed at a delayed follow-up, and that the parameters tracking behavioural responsiveness differ from those showing the largest between-group differences.

## 1 Introduction

Deafferentation of thalamocortical projections following severe acquired brain injury reduces excitatory synaptic input to cortical and thalamic neurons, inducing disfacilitation and a down-regulation of neuronal firing rates [1]. The resulting disruption of thalamocortical communication underlies many cases of disorders of consciousness (DoC), a condition characterized by impaired arousal and awareness [2], in which corticothalamic integrity is linked to the level of behavioral responsiveness [3]. These physiological disturbances are reflected in resting-state electroencephalography (EEG), since the thalamus plays a central role in the generation of alpha-band activity (8–13 Hz) through interactions between cortical and thalamic oscillators [4]. Patients with DoC show weakened or almost absent alpha-band activity, along with a shift towards slow-wave dominance relative to healthy conscious individuals [5, 6, 7]. Within the mesocircuit framework, emergence from DoC is hypothesized to reflect progressive restoration of thalamocortical drive [8], making corticothalamic circuits a primary target for intervention [9].

Non-invasive brain stimulation (NIBS) techniques have emerged as promising interventions for neurological conditions affecting cortical excitability and network dynamics [10]. Among these techniques, transcranial alternating current stimulation (tACS) is distinguished by its ability to modulate specific endogenous oscillatory frequencies via a low-intensity sinusoidal current applied through the scalp. Its proposed mechanisms include entrainment of endogenous oscillators during stimulation and aftereffects are attributed to synaptic plasticity that outlast the sinusoidal current stimulation [11, 12, 13]. In healthy individuals, alpha-frequency tACS protocols have reported frequency-specific modulation effects on alpha-band activity and aftereffects consistent with long-term potentiation-like mechanisms [14, 13]. In patients with DoC, thalamocortical deafferentation substantially reduces but does not completely eliminate residual corticothalamic connectivity [8, 15], leaving excitatory synaptic substrates available for modulation. Alpha-frequency tACS therefore modulate oscillatory activity supported by these residual connections and, in turn, corticothalamic loop gains. However, quantifying whether tACS modifies the physiological parameters of the corticothalamic loop, such as loop gains and synaptic kinetics, is not possible from conventional EEG analyses, and direct measurements of these parameters would require invasive thalamic recordings [16].

To address this, we employed the biophysical neural field model (NFM) of Robinson and colleagues [17, 18, 19, 20], which approximates the non-linear dynamics of large neuronal populations [21] and reproduces the EEG power spectrum from a loop of cortical and thalamic populations [18]. Crucially, the model can be fitted to empirical spectra and provides non-invasive estimates of physiological parameters, enabling tracking of measures such as corticothalamic loop gains and synaptic kinetics over the course of a stimulation protocol. Previous applications of this NFM used these parameters to differentiate conscious wakefulness from sleep and pathological DoC states [22] and to characterize the corticothalamic configurations underlying aberrant spectra in DoC [23, 24]. However, its application in the context of NIBS has remained confined to theoretical simulations of suprathreshold protocols (theta-burst stimulation and rTMS) [25, 26].

In this study, we combined longitudinal high-density EEG with this corticothalamic NFM to estimate changes in loop gains and synaptic rate constants during and after a 5-day, 10-Hz tACS protocol. Six patients with acute-to-subacute DoC received active tACS and five received sham. Resting-state EEG was acquired before and after each tACS/sham session and at 24 hours and 7 days post-intervention. We adressed two main questions. First, do NFM-derived corticothalamic parameters change differently after active versus sham tACS, within sessions, across the five days or even after the protocol, potentially providing a viable non-invasive approach to characterize the preliminary electrophysiological effects of tACS in severely injured brains? Second, which parameters track concurrent behavioral responsiveness, and are they the same as those showing between-group differences?

## 2 Methods

### Ethical approval and registration

The study was approved by the CIUSSS du Nord-de-l’Île-de-Montréal Research Ethics Board (Project ID 2021-2279) and registered on ClinicalTrials.gov (NCT05833568). Data were collected as part of the pre-specified validation phase of a registered two-phase trial [9], to which we refer the reader for detailed information on inclusion and exclusion criteria. Written informed consent was obtained from each participant’s legal representative prior to enrolment. For the original pilot protocol we refer the reader to [9]. The main study detailing the empirical assessment of the tACS-related behavioral and EEG changes in the cohort is currently in progress and will be published at a later date.

### Sample

The study cohort consisted of eleven adult (*≥*18 years) patients in the acute DoC phase (confirmed by two consecutive Coma Recovery Scale-Revised (CRS-R) assessments), recruited from the ICU of Hôpital du Sacré-Cœur de Montréal (*≤*28 days post-injury). Patients were allocated to active and sham groups according to a fixed-sequence allocation, as specified for the validation phase. Both clinical teams and the participants’ families remained blind to allocation; all but one research team member were blinded during data acquisition, given the visible tACS artefacts on the EEG. The authors who conducted the modelling analyses were also blinded to group assignment until after all model fits and tests had been completed.

Table 1 shows the demographic and clinical characteristics of the sample, while Supplementary Table T1 shows the CRS-R scores, including subscales for all participants and timepoints.

**Table 1:** Demographic and clinical characteristics.

|  | **Active (n = 6)** | **Sham (n = 5)** |
|---|---|---|
| Age, years — mean (SD) | 37.2 (13.6) | 53.6 (22.0) |
| Sex — M / F | 5 / 1 | 3 / 2 |
| Time since injury on Day 1, days — mean (SD) | 18.3 (7.4) | 20.8 (3.8) |
| CRS-R total score on Day 1 — mean (SD) | 9.3 (4.2) | 12.0 (3.0) |
| CRS-R total score at one week followup — mean (SD) | 15.2 (8.5) | 15.4 (4.2) |
| *Aetiology* |  |  |
| sTBI | 4 | 5 |
| Anoxic (CA) | 2 | 0 |
| *Diagnosis on Day 1 (pre-stimulation)* |  |  |
| UWS | 3 | 0 |
| MCS− | 0 | 2 |
| MCS+ | 2 | 3 |
| eMCS | 1 | 0 |
| *Diagnosis at one week post-protocol* |  |  |
| UWS | 2<sup>†</sup> | 0 |
| MCS− | 0 | 1 |
| MCS+ | 0 | 4 |
| eMCS | 4 | 0 |

sTBI: severe traumatic brain injury. CA: cardiac arrest. <sup>†</sup> Both patients that remained in UWS one week after the 5-day protocol had anoxic aetiology (cardiac arrest). All four sTBI patients in the active group reached eMCS.

### tACS protocol

tACS was administered using a GTEN 200 neuromodulation system (Magstim-EGI, Oregon, USA) with dual-function electrodes capable of delivering current and recording activity. The stimulation montage targeted bilateral parieto-occipital regions with five electrodes per hemisphere on the 128-channel EGI HydroCel Geodesic Sensor Net (supplementary Figure S1). Relative to the International 10–10 system, the right-hemisphere cluster comprised E83 (O2), E90 (PO8), E96 (P8), E84 (PO4), and E91 (between P4, P6, and PO6), and the homologous left-hemisphere cluster comprised E70 (O1), E65 (PO7), E58 (P7), E66 (PO3), and E59 (between P3, P5, and PO5). Active stimulation consisted of a sinusoidal current of 1 mA peak-to-peak amplitude delivered for 20 minutes, with 2 minute ramp-up/down. In the sham condition, the current was ramped up and down briefly at the beginning of the session to mimic cutaneous sensations but no sustained stimulation was delivered. The patients received 5 sessions of tACS/sham stimulation over the course of 5 days (Figure 1A). 5-minute resting state EEG recordings, as well as CRS-R assessments, were obtained before and after the stimulation, as well as 24 hours and 7 days after the last session (post-protocol), as specified in the protocol paper [9].

**Figure 1:**
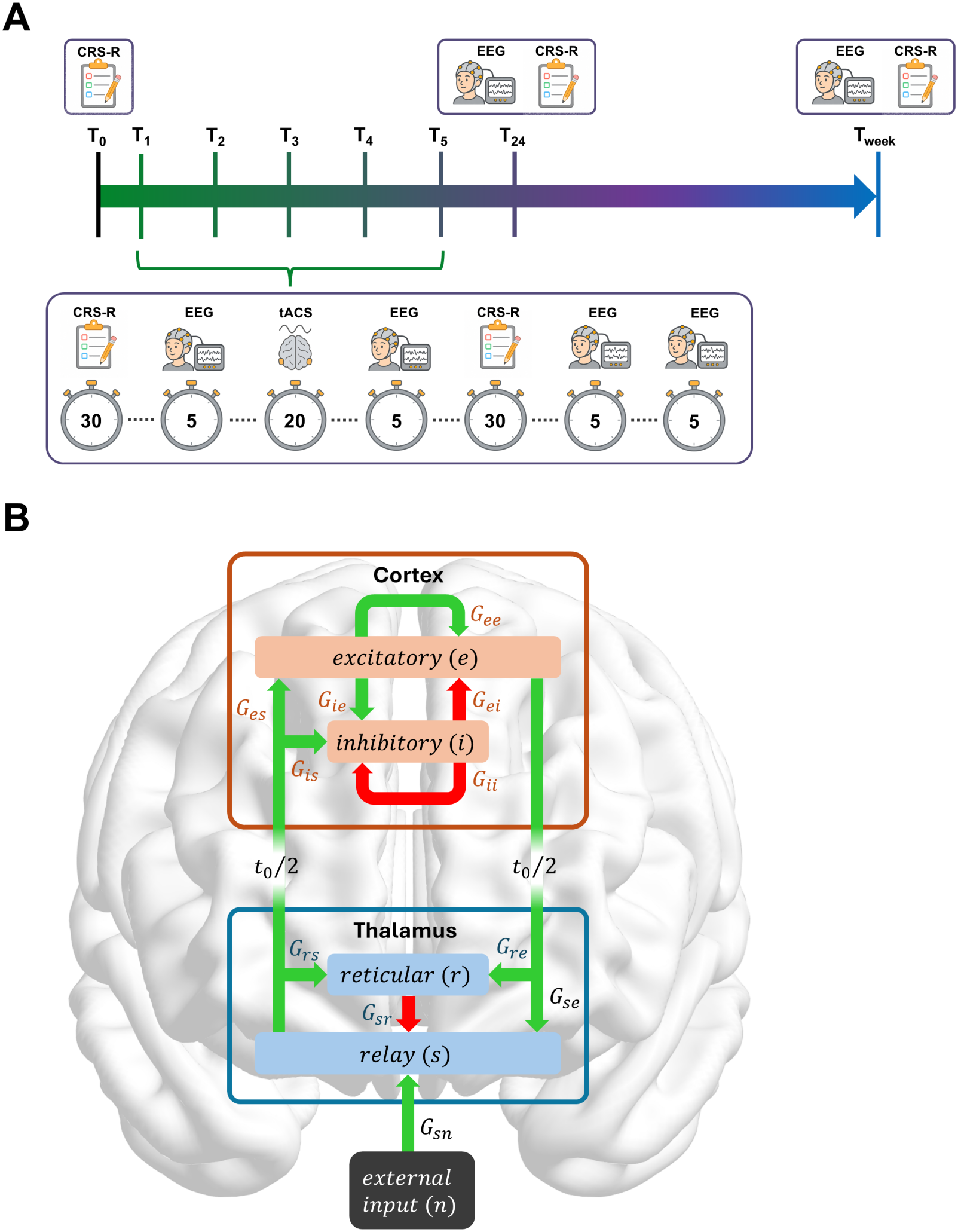
**A:** Timeline of the tACS protocol and experimental procedures relevant to the present study (adapted from [9]). *T*_0_ corresponds to the initial CRS-R assessment. The five intervention sessions (*T*_1_–*T*_5_) consisted of 20 minutes of active or sham tACS, preceded and followed by CRS-R assessments and 5-minute resting-state EEG recordings. Additional EEG recordings were acquired 60 and 120 minutes after stimulation. Follow-up EEG recordings and CRS-R assessments were obtained 24 hours (*T*_24_) and one week (*T*_week_) after the last stimulation session. Numbers indicate approximate durations in minutes. **B:** Schematic representation of the corticothalamic NFM. The model consists of cortical excitatory (*e*), cortical inhibitory (*i*), thalamic reticular (*r*), and thalamic relay (*s*, external input *n*) populations. The delay between the cortical and thalamic populations is denoted as *t*_0_. Excitatory connections are shown in green lines, while inhibitory connections are shown with red lines. The synaptic gains denoted *G_ab_* represent the response in population *a* due to input from population *b* [31]. The brain was visualized with BrainNet Viewer (http://www.nitrc.org/projects/bnv/ [43].)

### EEG acquisition and preprocessing

The EEG data were recorded with a EGI HydroCel Geodesic Sensor Net (Magstim-EGI, 128 electrodes) and preprocessed with MNE-Python [27]. The EEG was resampled to 250 Hz, band pass filtered between 1 and 55 Hz, and notch filtered at 60 Hz to remove power line interference. Bad channels were removed by means of visual inspection, non-scalp electrodes were removed, and the recordings were segmented into 10-second epochs. Artifacted epochs were removed automatically using a threshold of 2000 µV. Finally, an independent component analysis (ICA) was conducted to remove ocular and muscular artifacts. The EEG were re-referenced to a common average reference.

### Corticothalamic model and parameter fitting

We fitted the corticothalamic NFM model to the resting-state EEG recordings [17, 18]. The model represents the large-scale dynamics of four interconnected neuronal populations: cortical excitatory (*e*), cortical inhibitory (*i*), thalamic relay (*s*), and thalamic reticular (*r*), coupled via synaptic gains (Figure 1B). The model produces an analytical expression for the EEG power spectrum as a function of these gains and synaptic kinetic parameters. The full mathematical derivation, including the sigmoid firing-rate function, the mean-field potential equations, and the wave equation for axonal propagation is detailed in [20, 28] and reproduced in the Supplementary Material.

The full corticothalamic model incorporates numerous parameters to reflect specific physiological gains *G_ab_* between populations a and b (see Figure 1). However, estimating all of them simultaneously can result in low parameter identifiability [29, 22, 23]. This is due to different combinations of parameters that produce similarly accurate fits to the empirical spectra, reducing the physiological interpretability of individual values [30]. To prevent this, steady-state linear synaptic gains between model populations can be reduced to a lower-dimensional parameter space [31, 22]. We therefore mapped the model into the reduced parameter space composed of the intracortical loop gain (*S_CC_*, corresponding to *X* in [20, 31]), corticothalamic loop gain (*S_CT_*, corresponding to *Y*), intrathalamic loop gain (*S_IT_*, corresponding to *Z*), synaptodendritic decay rate (*α*), synaptodendritic rise rate (*β*), corticothalamic delay (*t*_0_), and an EMG component, as also adopted in [22, 23]. These terms and their relation to other parameters in the model are also detailed in the Supplementary Material.

Fitting these reduced macroscopic parameters provides a simplified but more robust estimate of the corticothalamic loop parameters across repeated recordings, minimizing model sloppiness and allowing longitudinal changes in the fitted parameters to be examined. To estimate the model parameters from the empirical EEG data, we used the BrainTrak toolbox in MATLAB [31, 32]. The optimization process aims to minimize the chi-squared error between the empirical and simulated power spectra generated by the model using a Markov Chain Monte Carlo sampling algorithm. A more detailed description of the method and the fitting procedure can be found in [32].

The model fitting returns six physiological parameters and one EMG term. *S_CC_* reflects how strongly cortical neurons recurrently drive one another: high values indicate that cortical activity is dominated by local recurrent loops rather than by input from the thalamus, a pattern associated with low-arousal and brain-injured states. *S_CT_* reflects the net balance of excitatory and inhibitory corticothalamic feedback. Larger values indicate a shift towards net excitatory feedback, associated with higher arousal and the generation of alpha rhythms. The reduced model imposes an upper bound of 1 on *S_CC_*, while linear stability requires *S_CC_*+ *S_CT_ <* 1. Values of *S_CC_* close to unity, as observed in DoC and deep sleep [22], leave little room for further increases in *S_CC_* and constrain the range of positive *S_CT_* values. *S_IT_* reflects the normalized strength of the inhibitory intrathalamic loop between the reticular and relay nuclei. It is non-negative by construction, with higher values indicating stronger intrathalamic inhibitory feedback. The synaptic rate constants *α* and *β* characterize the decay and rise of the cell-body potential response, respectively. These parameters differ across states of arousal and consciousness, with slower decay kinetics observed during deep sleep and faster rise kinetics in patients with severe brain injury [22, 25]. *t*_0_ reflects the round-trip delay between the cortical and thalamic populations (it is constrained to a range of 75–140 ms during fitting). Finally, the EMG term captures residual electrical noise from pericranial muscles above 25 Hz and it is included to improve spectral fit quality but does not necessarily reflect neural activity.

We fitted the model parameters to the average power spectrum of all channels in the resting-state pre-tACS and post-tACS recordings from each of the 5 sessions, as well as the resting-state recordings obtained 24 hours and 7 days after the last session. The power spectrum was obtained via the Welch method, in the frequency range 1-40 Hz, with a 5 second segment length with 50% overlap. To control for the potential contamination of high-frequency muscle activity, the fitting was repeated on the 1-25 Hz range, and the one-week group comparisons were recomputed on those estimates. To account for the potential variability in parameter estimation during the model fitting (due to the random seed in BrainTrak) biasing the measured changes in parameters after the protocol, we refitted the pre-stimulation power spectra from Day 1 pre-tACS and 7 days after the last session 100 times per recording, using independent random seeds. We compared the resulting distribution of differences between pre-tACS EEG from day 1 and 7 days after the last session with the same change obtained from the original fits, and evaluated if the standard deviation of the parameters changes in the 100 runs exceeded the original values of the parameter change. Model fitting used the BrainTrak toolbox in MATLAB (R2019a, MathWorks) [32]. All subsequent statistical analyses used Python (v3.11) with the SciPy [33] and statsmodels libraries [34].

### Statistical Analysis

#### Parameters of interest

Our hypothesis concerned corticothalamic loop gains. We therefore designated the three loop gains (*S_CC_*, *S_CT_*, *S_IT_*) as parameters of primary interest, with *S_CT_*, the loop targeted by alpha-frequency stimulation, as the principal parameter, on mechanistic grounds [8]. *α*, *β* and *t*_0_ were considered secondary; the EMG term was treated as a control for muscle contamination.

#### Associations with behavioural responsiveness assessments

To explore associations between NFM parameters and concurrent bedside behavioural assessments, model parameters from pre-stimulation recordings (Days 1–5) and the 24-hour and 1-week follow-ups were related to concurrent CRS-R total and subscale scores using repeated-measures correlation [35], implemented with the pingouin package [36] in Python. To account for potential common temporal trends, we added session as a categorical fixed effect to the repeated-measures ANCOVA using statsmodels, retaining participant-specific intercepts, which also account for time-invariant group membership. Partial correlations were computed between the residuals of the model parameters and CRS-R scores after removing participant and session effects. The adjusted models had 58 residual degrees of freedom for the CRS-R total score and arousal subscale (76 observations) and 57 for the other five subscales (75 observations).

#### Longitudinal analyses

To assess the longitudinal impact of the tACS intervention, we evaluated both the day-to-day trajectory (Days 1–5) and the changes in model parameters from Day 1 to the 24-hour and 1-week follow-ups. The day-to-day trajectory was modelled with linear mixed models, with the continuous daily baseline parameters as the dependent variable and Time (Days 1–5), Group (active vs. sham), and their interaction as fixed effects. To account for repeated measures and intra-subject variance inherent in the DoC population, participant identity was included as a random intercept. Acute treatment effects were also evaluated using linear mixed-effects models with the post-minus-pre change as the dependent variable, Day (Days 1–5), Group, and their interaction as fixed effects, and participant as a random intercept.

The signed changes in parameter values from the pre-stimulation recording on Day 1 to the 24-hour and 1-week follow-ups (both pre-specified timepoints of the trial protocol [9]) were compared between the active and sham groups using two-sided exact Mann–Whitney *U* tests. Rank-biserial correlations (*r_rb_*) were calculated as *r_rb_* = 2*U/U*_max_ *−* 1, where *U* is the statistic for the active group and *U*_max_ = *n*_active_*n*_sham_, with *n*_active_ and *n*_sham_ denoting the number of participants in each group. Positive values indicate more positive changes in the active group, and absolute effect sizes are shown in Figure 2C. Percentile 95% confidence intervals for *r_rb_* were estimated using a nonparametric bootstrap of participant-level changes, resampling participants with replacement within each group. The complete bootstrap distribution was evaluated by enumerating the distinct resamples and weighting them by their probabilities. Given the exploratory nature of the study and the small sample size, uncorrected *p*-values were reported across the seven fitted parameters at both follow-up timepoints, with emphasis placed on effect sizes and the direction of changes. The results should therefore be interpreted as exploratory.

**Figure 2:**
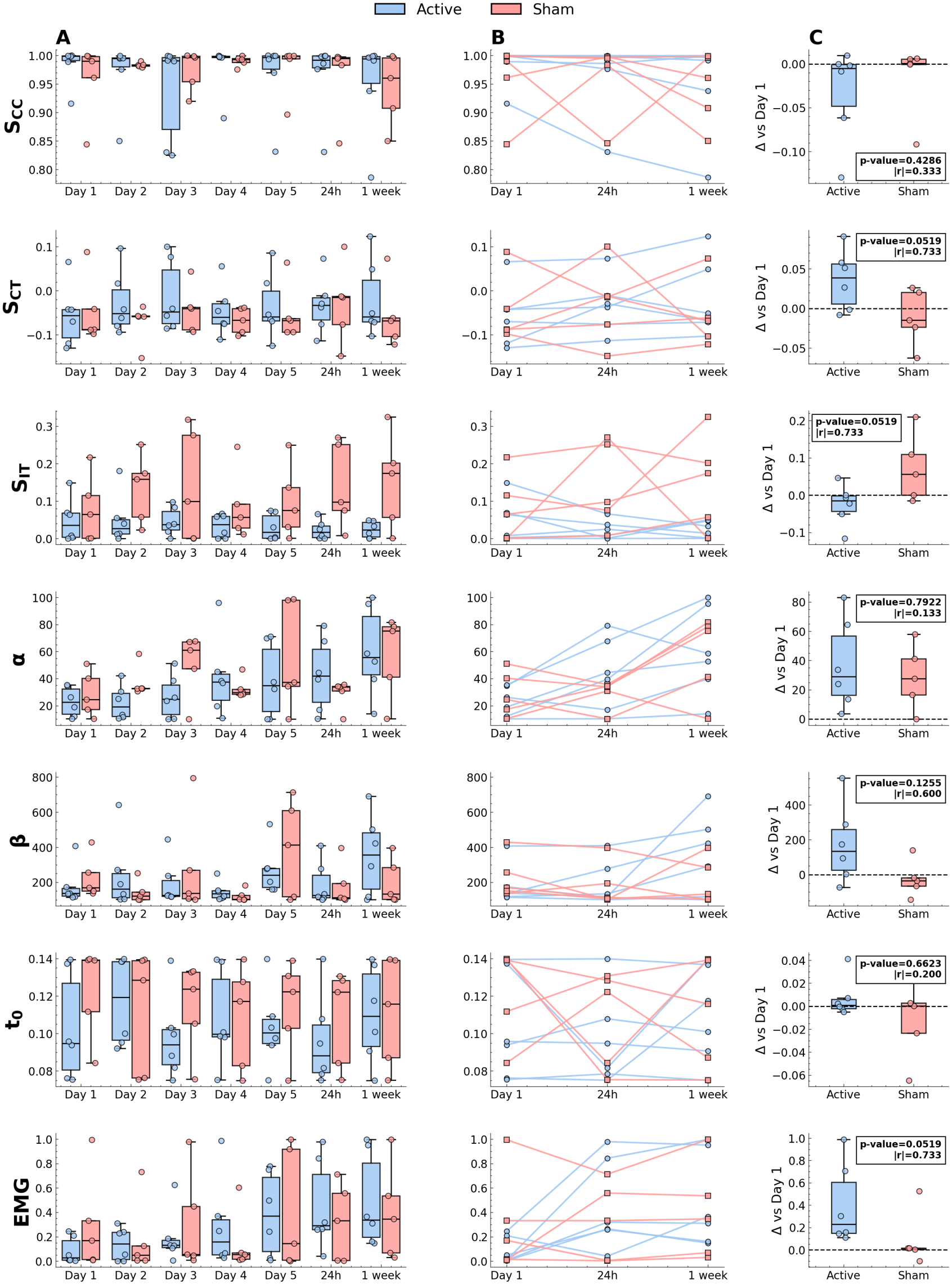
Longitudinal trajectories of the model parameters *S_CC_* (intracortical loop gain), *S_CT_* (corticothalamic loop gain), *S_IT_* (intrathalamic loop gain), *α* (decay rate of the cell-body potential), *β* (rise rate of the cell-body potential), *t*_0_ (corticothalamic delay, in seconds), and EMG. Blue: active tACS; red: sham. A: Boxplots of parameter estimates before stimulation on Days 1–5 and at the 24-hour and 1-week post-protocol follow-ups. B: Individual participant trajectories from Day 1 to the 24-hour and 1-week follow-ups. Circles and squares denote active and sham participants, respectively. C: Participant-level changes from Day 1 to the 1-week follow-up, with two-sided exact Mann–Whitney *U* test *p*-values and absolute rank-biserial effect sizes.

## 3 Results

### Longitudinal trajectories of the model parameters

Figure 2A shows boxplots with the trajectories of the estimated parameters across the 5 tACS/sham sessions, obtained during the pre-stimulation resting state EEG recordings, as well as 24 hours and 7 days after the last session. Figure 2B shows individual participant trajectories from Day 1 to the 24-hour and 1-week post-protocol follow-ups. Mean within-session changes (post-tACS/sham minus pre-tACS/sham) are shown in supplementary Figure S2. Figure 2C shows the long-term changes of the model parameters (1 week after the last session vs. first session baseline).

To quantify changes in the model-derived parameters, we first evaluated the day-to-day trajectories (days 1-5). The linear mixed models showed no significant Group *×* Time interactions across parameters (all *p >* 0.05). No significant Group × Day interactions or overall Active-versus-Sham differences were observed either for any parameter in the acute treatment effects (all *p >* 0.05). We then compared the change from Day 1 to the 24-hour and 1-week follow-ups between groups using Mann–Whitney *U* tests and rank-biserial correlations (*r_rb_*). None of the 24-hour between-group comparisons reached statistical significance (all uncorrected *p ≥* 0.082). At 24 hours, the effect size for *S_CT_* was small (*r_rb_* = 0.067, 95% CI [−0.733, 0.800], *p* = 0.9307), whereas for *S_IT_* it was already large (*r_rb_* = *−*0.667, 95% CI [−1.000, 0.000], *p* = 0.0823). Signed rank-biserial correlations, percentile 95% confidence intervals and uncorrected *p*-values for all parameters at both follow-ups are reported in Supplementary Table T2.

The *S_CC_* parameter was very close to 1, the stable upper limit, for both groups over the course of the sessions, showing an overall tendency for strong intracortical coupling, in accordance with states of unconsciousness showing *S_CC_* values in the range 0.9 *±* 0.1 [22]. In the long term, the parameter remained at similar values near 1 in the sham group, whereas in the active group it decreased slightly in some participants and remained unchanged in others. The one-week between-group contrast was not significant (*r_rb_* = *−*0.333, 95% CI [−1.000, 0.400], *p* = 0.4286).

The average of the *S_CT_* parameter remained negative during most pre-stimulation recordings for both groups. However, active patients showed an overall increase in their corticothalamic loop gain, evident in the long-term increase present in most patients in the active group compared to the sham group (Figure 2C). This one-week between-group contrast in corticothalamic loop gain (*S_CT_*) showed a large effect size (*r_rb_* = 0.733, 95% CI [0.200, 1.000], *p* = 0.0519). Higher *S_CT_* values are indicative of wake states and are a requirement for strong alpha peaks [31, 22].

The *S_IT_* parameter remained at approximately the same level in the active group as in the baseline assessments over the course of the sessions. Ultimately, the intrathalamic loop gain decreased slightly in the long term in the active group and increased in the sham group. The one-week comparison of *S_IT_* showed a large effect size (*r_rb_* = *−*0.733, 95% CI [−1.000, −0.200], uncorrected *p* = 0.0519).

The active group showed a monotonic increase in the pre-stimulation *α* parameter over the course of the sessions, and at 24 hours and 1 week after the last session. The sham group experienced a net increase 7 days after the last session, but its baseline evolution was much more erratic than that of the active group. The long-term change did not differ significantly between groups (*r_rb_* = 0.133, 95% CI [−0.600, 0.800], *p* = 0.7922). The *β* parameter also showed a slight increase 7 days after the last session for the active group. The long-term change in synaptic rise rate (*β*) showed a large effect size (*r_rb_* = 0.600, 95% CI [−0.067, 1.000], *p* = 0.1255). The one-week change in corticothalamic delay *t*_0_ did not differ significantly between groups (*r_rb_* = 0.200, 95% CI [−0.600, 0.867], *p* = 0.6623).

The EMG parameter showed a large one-week between-group contrast (*r_rb_* = 0.733, 95% CI [0.200, 1.000], *p* = 0.0519), with a greater increase in the active group. This term reflects EEG power above 25 Hz related to pericranial muscles, which has been shown to be higher in wake than in sleep states [32]. In a sensitivity analysis restricted to patients with sTBI (four active and five sham), the directions of all seven one-week rank-biserial effect sizes were preserved (supplementary Figure S3). Large effect sizes remained for *S_CT_* (*r_rb_* = 0.80, 95% CI [0.20, 1.00], *p* = 0.0635) and *S_IT_* (*r_rb_* = *−*0.70, 95% CI [−1.00, −0.10], *p* = 0.1111). No between-group contrast at either follow-up reached conventional significance in this restricted sample.

### Control analysis restricted to 1-25 Hz

The 1–25-Hz refit preserved the direction of the one-week between-group contrasts for *S_CT_*, *S_IT_*, and *β*, although the effect sizes were smaller than in the full-spectrum analysis (*S_CT_* : *r_rb_* = 0.533, 95% CI [−0.200, 1.000], *p* = 0.1775; *S_IT_* : *r_rb_* = *−*0.600, 95% CI [−1.000, 0.067], *p* = 0.1255; *β*: *r_rb_* = 0.467, 95% CI [−0.267, 1.000], *p* = 0.2468). The EMG contrast was also attenuated (*r_rb_*= 0.533, 95% CI [−0.133, 1.000], *p* = 0.1775). The increase in *α* relative to baseline was reduced in both groups, and the one-week between-group comparison remained nonsignificant (*r_rb_* = 0.267, 95% CI [−0.467, 0.933], *p* = 0.5368). All *p*-values are uncorrected. See supplementary Figure S4 for the complete display of the results.

### Evolution of the model parameters in state space

We plotted the *S_CC_* and *S_CT_* parameters against each other as in [22]. The intracortical *S_CC_* and corticothalamic *S_CT_* loop gain parameters are intrinsically related to each other: *S_CC_* +*S_CT_* = 1 places the model in a saddle-node bifurcation, and thus participants whose parameters are over this limit are in unstable brain states such as epileptic seizures [19]. However, values just below *S_CC_* + *S_CT_* = 1 indicate higher criticality, a key indicator of consciousness [37, 38, 39]. More interestingly, Assadzadeh and colleagues found that a value of *S_CC_ − S_CT_≈* 0.73 separated conscious and wake states from deep sleep and DoC patients [22].

Figure 3 shows the trajectories of the participants over the course of the sessions, as well as 24 hours and 7 days after the last session, both *S_CC_* against *S_CT_*, and *S_CC_* +*S_CT_* against *S_CC_ −S_CT_*. In the active group one eMCS patient crossed the *S_CC_ − S_CT_* = 0.73 threshold a week after the last session, while another MCS patient improved to an eMCS state and moved closer to the threshold within the same post-protocol timeline. Participants in UWS did not increase in *S_CT_* (corticothalamic gain) over the sessions, and all remained at higher *S_CC_ − S_CT_* values. In the sham group, some participants also moved toward the threshold. Individual trajectories were non-monotonic in both groups, consistent with the clinical fluctuation characteristic of this population. In the supplementary material we discuss three specific participant’s trajectories in more detail (supplementary Figure S5).

**Figure 3:**
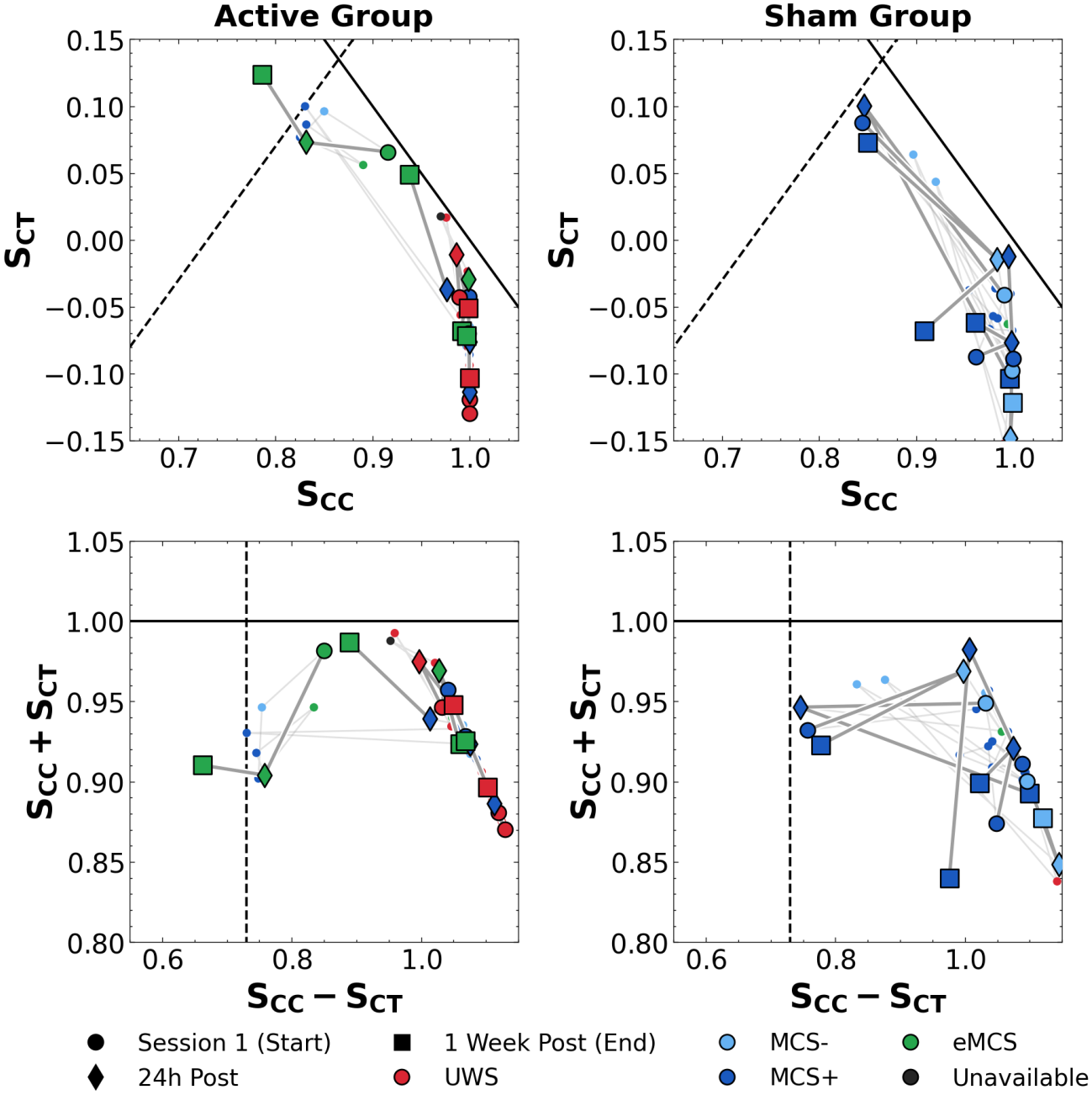
*S_CC_* and *S_CT_* parameters in both the active tACS (left) and sham (right) participants. The first row shows *S_CT_* against *S_CC_* in the active group. The second row shows *S_CC_− S_CT_* against *S_CC_* + *S_CT_*. In all subplots the dashed line represents the value *S_CC_* + *S_CT_* = 1, while the continuous line represents the value *S_CC_ − S_CT_* = 0.73. Participants are color coded (red: UWS, blue: MCS, dark blue: MCS+, green: eMCS, dark grey: unavailable clinical assessment). Baseline values for the first tACS session are represented by circles, 24 hours after the last session by diamonds, and 7 days after the last session by squares.

### Correlation of model parameters with behavioral assessments

Because both model parameters and CRS-R scores could change over time as patients recovered, we examined their within-participant associations after adjusting for session (Figure 4). Figure 4A shows partial correlations between the *S_CC_*, *S_CT_*, *S_IT_*, *α* and *β* parameters and concurrent CRS-R total scores. Only *α* was positively associated with the total score at the nominal significance level (partial *r* = 0.330, *p* = 0.010). Among the six subscales (Figure 4B), only arousal retained a significant association with *α* (partial *r* = 0.321, *p* = 0.012).

**Figure 4:**
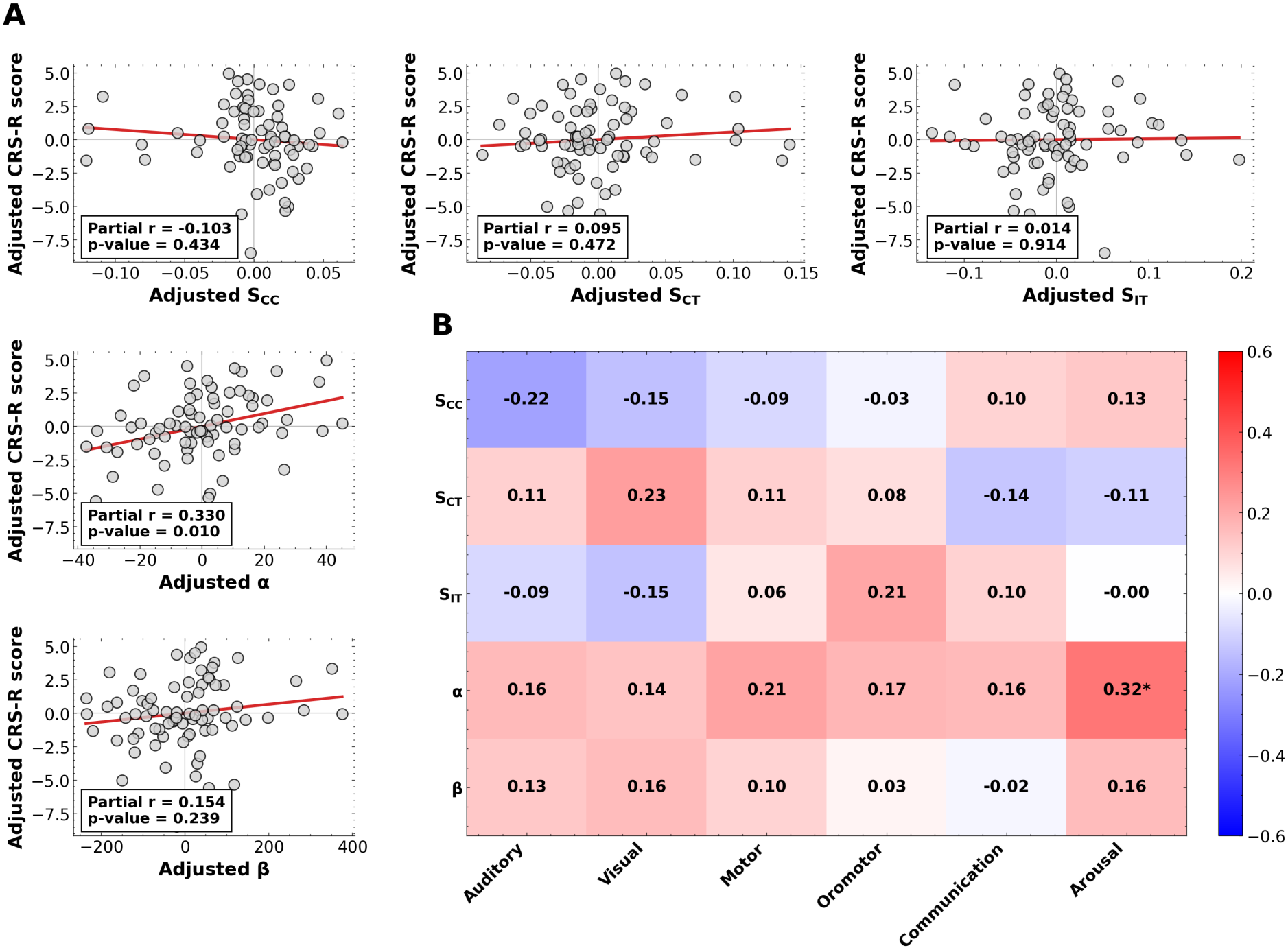
A: Partial correlations and uncorrected *p*-values between the *S_CC_*, *S_CT_*, *S_IT_*, *α* and *β* parameters and concurrent CRS-R total scores across the seven time points, after accounting for participant identity and session. Each point represents the residuals of the model parameter and CRS-R score after removal of participant and session effects. The red lines show the common adjusted within-participant association. B: Partial correlations between the model parameters and the six CRS-R subscales, adjusted for participant and session. *^∗^p <* 0.05.

For comparison, repeated-measures correlations without adjustment for session (supplementary Figure S6) showed a positive association between *α* and the CRS-R total score (*r* = 0.496, *p <* 0.001) and each of the six subscales (*r* = 0.27–0.40, all uncorrected *p <* 0.05). No significant association with the total score was detected for *S_CC_* (*r* = *−*0.165, *p* = 0.184), *S_CT_* (*r* = 0.112, *p* = 0.371), *S_IT_* (*r* = *−*0.006, *p* = 0.959) or *β* (*r* = 0.211, *p* = 0.088). The negative association between *S_CC_* and the auditory subscale (*r* = *−*0.27, *p <* 0.05) did not persist after session adjustment. Repeated-measures correlations for *t*_0_ and the EMG component are shown in supplementary Figure S7.

### Numerical stability of parameter estimation

Supplementary Figure S8 shows the numerical stability of the 1 week after the protocol vs. pre-tACS on the first day recordings for all the estimated parameters. Across participants, the absolute Day 1-to-1-week change from the original fits exceeded one SD of the repeated-fit changes in 4 of 11 participants for *S_CC_*, 7 of 11 for *S_CT_*, 7 of 11 for *S_IT_*, 7 of 11 for *α*, 3 of 11 for *β*, 6 of 11 for *t*_0_, and 6 of 11 for the EMG nuisance parameter. Thus, most individual *β* and *S_CC_* changes were smaller than the variability observed when the same spectra were refitted, which indicates that the results from these two parameters should be interpreted with caution. As a sensitivity analysis, we also repeated the *α*–CRS-R total-score correlation after independently selecting one of the 100 refits for each participant’s Day 1 and 1-week recordings, while retaining the original estimates for the other five sessions. Across 10,000 draws, the time-adjusted correlation remained positive (median: *r* = 0.340. The middle 95% correlation range was 0.219–0.446), with *p <* 0.05 in 91.8% of draws.

## 4 Discussion

In this study, we explored whether NFM-derived corticothalamic parameters change differently after active versus sham tACS, and which parameters track concurrent behavioral responsiveness. Previous applications of this model to NIBS were simulations of suprathreshold protocols, in which the induced field is strong enough to directly trigger firing [25, 26]. Instead, tACS relies on a weak sinusoidal current that may modulate activity in residual neural circuits, which is what the loop gains in this model quantify. The principal finding was of a temporal nature. Across the five days of the protocol, no parameter differed between groups, although parameters evolved over time. The largest exploratory between-group contrasts appeared only at the one-week follow-up, in the corticothalamic loop gain, the intrathalamic gain and the synaptic rise rate. Although this pattern cannot be distinguished from differential spontaneous recovery in this sample, it did not involve the parameter that tracked behavioral responsiveness: after adjustment for time, the synaptic decay rate *α* was associated with CRS-R scores but did not differ between groups. Model-derived parameters may therefore help separate patients’ clinical state from a possible intervention-related signal, a distinction not available from behavioral scales alone, and suggest that such signals may only become detectable after the protocol has ended.

When measured a week after the last session, three model parameters showed large, uncorrected between-group effect sizes that did not reach conventional statistical significance. The corticothalamic loop gain (*S*_CT_), quantifying the strength of the dialogue between the cortex and the thalamus, increased in the active group; the intrathalamic loop gain (*S*_IT_) reflecting the strenght of reticular inhibition within the thalamus, decreased, and the synaptic rise rate *β*, which indicates at what speed a neuronal population begins to respond to incoming input, increased. *S*_CT_ remained mostly negative, as expected when *S_CC_* is close to 1, indicating that the inhibitory pathway through the reticular nucleus continued to dominate over the excitatory pathway through the thalamic relay. Its increase at one week in the active group may therefore indicate a reduced imbalance rather than a restored excitatory drive, an imbalance that is central to impaired consciousness in the mesocircuit framework [8]. The decrease in *S*_IT_ is consistent with this reduced imbalance, as it corresponds to a thalamic output less constrained by local inhibition, while the increase in *β* indicates that neuronal populations engaged incoming input more rapidly than at baseline. Taken together, these model-derived changes are consistent with a smaller inhibitory imbalance in the corticothalamic loop of the active group one week after the protocol.

Multi-session protocols are generally designed on the assumption that repeated stimulation should result in accumulated effects, detectable at the end of the protocol. That was not observed in this case. Parameter values did evolve over the protocol, as *α* increased progressively for both groups and *S*_CT_ showed a modest within-session increase in the active group more marked by the third session, yet the largest between-group contrasts appeared with *S*_CT_, *S*_IT_ and *β* when measures were acquired after days of delay once the repeated protocol had stopped (supplementary Figure S2). The corticothalamic delay *t*_0_ remained stable and within physiological range, which in this framework would be associated with a loop that retained the timing that sets its resonance frequency [18, 20]. The *S*_CT_, in parallel, remained mostly negative, implying insufficient gain for that resonance to appear as a spectral peak within this time frame. Resonance was therefore weakly expressed rather than absent, and the deficit of the loop to which tACS was delivered may be better explained by gain than by timing: that is the loop still oscillates at its own frequency, but too weakly for that oscillation to emerge as a spectral peak [18, 20, 31, 22]. A rhythmic field delivered near that frequency would therefore act on an existing resonance rather than having to create one. The stability of *t*_0_ is consistent with this interpretation, as it represents the axonal conduction time between the cortex and the thalamus, whereas the loop gains represent the strength of the synaptic connections in this configuration [20]. The observed combination of changing gain estimates and a relatively stable delay is compatible with a change in effective coupling.

The underlying mechanisms of tACS that would produce after-effects outlasting the intervention remain undetermined. tACS is distinguished by its alternating polarity and imposition of a rhythm, much different than modalities like tDCS which injects a direct current that shifts the membrane potential in a unidirectional manner. tACS biases the membrane potential in a periodic manner, with its online effects generally attributed to acute entrainment of oscillatory activity. Whether entrainment gives rise to lasting synaptic change, and its associated pathways, remains debated [40, 41], and the offline after-effects of tACS are less well characterized than those of tDCS.

The possible delayed pattern in the parameter estimates is compatible with plasticity rules previously implemented in this NFM. The estimated loop gains are built from the strength of the connections between neuronal populations, and these same connection strengths are what models of synaptic plasticity allow to evolve over time [26], so that a change in *S_CT_* between recordings could be consistent with altered effective corticothalamic coupling within the model. Delayed change of this kind is also compatible with calcium-dependent metaplasticity, such as the Bienenstock-Cooper-Munro (BCM) framework [42], previously shown in this model by [25]. In BCM theory, the synaptic weight modification is driven by neural activity causing calcium influx via NMDA receptors, which triggers a protein cascade [25]. The plasticity signal does not modify the synaptic weights immediately, but experiences a transduction delay before the weights settle at a new value [26]. One possibility is that repeated stimulation engaged a slow-acting process of this kind, with a possible between-group difference appearing at the 1-week follow-up rather than accumulating during the protocol itself. This is consistent with the argument that single tACS sessions primarily induce short-term entrainment, whereas repeated multi-day modulation protocols may be required to engage longer-lasting plasticity mechanisms, such as late-phase LTP [14]. An illustrative simulation based on the BCM principles from [25, 26] (Supplementary Figure S9) shows that a delay of this order is theoretically attainable within this framework when its parameters are chosen to reproduce the observed range of *S_CT_*.

At the synaptic level, the parameters *α* and *β* represent the decay and rise rates of the cell-body potential, respectively, and together account for the low-pass filtering driven by synaptodendritic neurotransmitter dynamics [22]. We observed that *β* displayed a large long-term increase exclusively in the active tACS group, whereas *α* increased globally across both the active and sham groups. Previous applications of this model have shown that slower decay rates (lower *α*) characterize deep sleep [22]. Therefore, the general increase in *α* observed across both groups could reflect an environmental arousal effect, shifting the network away from slow dynamics towards a more wake-like, excitable baseline. This interpretation is consistent with the positive within-participant association between *α* and the CRS-R total score after adjustment for session, with arousal being the only subscale that retains a significant association. Nonetheless, restricting the model fits to 1–25 Hz attenuated the increase in *α* in both groups, suggesting a contribution from spectral activity above 25 Hz. No significant between-group contrast was detected in either frequency range, consistent with *α* tracking behavioural responsiveness rather than reflecting a stimulation-specific change.

In contrast, the increase in the fitted synaptic rise rate *β* in the active group might be compatible with a stimulation-related change, although its specific cause cannot be identified from these data. Assadzadeh et al. found *β* to be higher in DoC patients than in healthy participants across states of arousal [22], so an increased synaptic response in brain injured patients may suggest values shifting away from those of healthy participants. Because *β* controls the high-frequency attenuation of the synaptodendritic response, a higher value is tied to increased spectral components above 20 Hz [20, 29], the same region captured by the EMG nuisance term, which also showed a large between-group contrast. Both contrasts were attenuated when the model was refitted on the 1–25 Hz range, so a contribution of high-frequency activity, including muscle, to the *β* contrast cannot be excluded.

Several features support the fitted power spectrum parameters to this dataset as physiological estimates, with values of *S*_CC_ near 1 in both groups, a range previously reported by [22] for patients with DoC. Additionally, the synaptic decay rate *α* was associated with concurrent CRS-R total scores within-subject, including adjustment for time. This latter parameter increased in both groups as behavioral responsiveness improved, tracking recovery irrespective of the intervention protocol, better characterized as an index of the state of the system rather than of any particular intervention. The *S*_CT_ and *S*_IT_ parameters showed the opposite pattern, showing between-group differences without a detected association with CRS-R. However, recovery-related explanations cannot be excluded. The EMG nuisance parameter also showed a large between-group contrast. Because CRS-R arousal subscores did not differ between groups, it should not be interpreted as greater arousal in the active group. Indeed, pericranial muscle activity captured above 25 Hz is higher in wakeful/aroused states than in low-arousal states [32].

### Implications

The strength of corticothalamic feedback (*S*_CT_) appeared to be informative in this design when comparing change from baseline to post protocol follow-ups between groups. It can also be informative to identify residual corticothalamic gain for subthreshold field to modulate, a hypothesis that requires aetiology-balanced samples. *S*_CT_ did not change in the two patients who remained in an unresponsive wakefulness state, both of anoxic etiology. Furthermore, this parameter may also be of relevance to investigate possible intervention-related changes in model-derived corticothalamic coupling, when behavioral responsiveness assessment is compromised by sedation, clinical constraints or motor impairments. However, this parameter (along with the corticothalamic delay *t*_0_) depends mainly on the alpha band spectral peaks (or lack thereof), which is precisely where the power spectrum of these patients is most altered. Therefore, reporting a credible interval for each fit would be necessary before a parameter value could be interpreted for an individual patient rather than compared between groups. Also, a possible use of *t*_0_, could be to improve the specification of tACS parameters, in particular the stimulation frequency, in a challenging population such as severe brain injury. The model provides an estimate of that residual resonance in patients whose spectrum does not allow an individual alpha frequency to be extracted, who therefore receive a fixed 10 Hz stimulation. Whether stimulation matched to this model-derived frequency engages the loop more effectively than a fixed protocol is testable, and would be a first application of these parameters to protocol design. Finally, NIBS protocols that limit change measurements to pre- and post-protocol might not capture changes that occur over time. Repeated post-intervention measurements, such as daily EEG recordings, are essential to allow more granular longitudinal tracking, allowing to distinguish changes that stabilize versus progressive change in time and also providing information on how long these differences take to express and persist. These cannot be inferred from single follow-up designs.

### Limitations

Given the exploratory nature of this pilot study and the small sample size, statistical power was limited, and nonsignificant results should not be interpreted as evidence of no effect. Delayed effects are difficult to separate from spontaneous recovery. This pilot phase did provide a sham comparison with a shared time since injury, the intensive care environment, and course of clinical care with sedation weaning, so that spontaneous recovery driven by time alone would be expected for both groups, though not necessarily at the same rate. The seven fitted parameters are not mutually independent. *S_IT_* carries the *α/β* ratio and *S_CC_* remained close to its upper limit in both groups, leaving little range in which change could be detected. Regarding the protocol, prior sedative regimen was not included as a covariate, and allocation followed a predetermined fixed sequence rather than randomization, as detailed in the protocol paper [9].

The small sample size has the additional limitation of injury asymmetry. The active group included two patients with anoxic brain injury, whereas all sham patients had sTBI. Restricting the analysis to sTBI preserved the directions and broadly similar magnitudes of the one-week contrasts, notably for *S_CT_* and *S_IT_* (supplementary Figure S3), suggesting that these effects were not driven solely by the two anoxic cases. The groups also differed in age (37.2 active vs. 53.6 years sham) and baseline behavioural responsiveness (three UWS patients in the active group, none in the sham group). Despite lower baseline CRS-R scores, the active group showed greater mean improvement at the one-week follow-up (5.8 versus 3.4 CRS-R score), with all four active sTBI patients reaching eMCS. Nevertheless, the sTBI-only analysis further reduced the sample size, and residual confounding from differences in baseline characteristics cannot be excluded.

Additionally, fitting the model to a whole-brain average spectrum adds an extra layer of approximation in severely injured brains. Fitting the model to separate cortical electrodes, or the stimulated cortical region could explore spatially-specific changes. However, this approach may be limited: previous work found no significant differences between frontal and parietal regions across a DoC dataset using the same model [23]. This lack of regional differences likely stems from the model fitting to the power spectrum itself, as the fitting error between the empirical and the model spectrum likely prevents subtler differences within the same cortical recordings to be captured.

Finally, the implementation of the BCM plasticity rules in the model was originally developed and tested with suprathreshold pulsed protocols of theta burst and repetitive transcranial magnetic stimulation (rTMS), which trigger firing directly rather than modulating it as a subthreshold field does. The correspondence with this data and these formulations is the delayed profile of the change, rather than a mechanism generalized from one modality to another. With only two post-protocol follow-up timepoints, the onset and duration of the possible delayed changes cannot be determined precisely. Additionally, a change in loop gain can also be compatible with the modulation of ascending neuromodulatory systems, or with non-specific effects of such intervention in an intensive care setting, which our approach cannot distinguish.

## Conclusion

Using an established NFM, we observed a possible delayed between-group pattern in model-derived corticothalamic parameters one week after a 5-day tACS 10-Hz protocol, not seen after sham. After adjustment for time, the synaptic decay rate *α* tracked CRS-R scores within patients, whereas the parameters showing between-group differences did not. We conclude that loop-level corticothalamic parameters can be tracked longitudinally after severe brain injury, the timing of measurement may determine whether intervention-related changes are captured, and these data provide effect-size estimates for adequately powered randomised studies.

## 5 Acknowledgments

The authors want to thank families and patients who accepted to participate in this study, as well as the hospital care team that allowed for this project to be conducted. This work was supported by the Canada Excellence Research Chair in Neuroplasticity. P.T. was in receipt of a NSERC Discovery Grant. This work was funded by ‘Centro de Investigación Biomédica en Red en Bioingeniería, Biomateriales y Nanomedicina (CIBER-BBN)’ through ‘Instituto de Salud Carlos III’ co-funded with ERDF funds.

## 6 Author contributions

Pablo Núñez (Conceptualization, Formal analysis, Investigation, Methodology, Software, Validation, Visualization, Writing—original draft, Writing—review & editing [lead]), Beatrice P. De Koninck (Conceptualization, Data curation, Formal analysis, Investigation, Methodology, Project administration, Validation, Writing—original draft, Writing—review & editing [lead]), Lín Cóngyŭ (Methodology, Software, Validation, Writing—review & editing), Catherine Duclos (Writing—review & editing), Olivia Gosseries (Writing—review & editing), Stefanie Blain-Moraes (Writing—review & editing), Steven Laureys (Writing—review & editing), Louis De Beaumont (Conceptualization, Investigation, Methodology, Writing—review & editing), Prejaas K.B. Tewarie (Conceptualization, Formal analysis, Investigation, Methodology, Software, Validation, Visualization, Writing—original draft, Writing—review & editing [lead]).

## 7 Conflict of interest

The authors declare that the research was conducted in the absence of any commercial relationships that could be construed as a potential conflict of interest.

## 8 Funding

This study is funded by the New Frontiers in Research fund (NFRFE-2021-00886). Doctoral training scholarship to BPDK is provided by the Fonds de recherche du Québec-Santé (BF2-313707) and Chaire Fondation Caroline Durand en traumatologie aigue de l’Université de Montréal. This work was supported by the Canada Excellence Research Chair in Neuroplasticity. P.T. was in receipt of a NSERC Discovery Grant. This work was funded by ‘Centro de Investigación Biomédica en Red en Bioingeniería, Biomateriales y Nanomedicina (CIBER-BBN)’ through ‘Instituto de Salud Carlos III’ co-funded with ERDF funds.

## 9 Data and code availability

To ensure data quality, a double data entry process was implemented for all measurements. The collected data were stored on an on-site secured network infrastructure with regular backups on a maintained, dedicated server. To ensure confidentiality, each participant was assigned a unique anonymized ID, and the corresponding file linking to their original information was encrypted and securely stored. MATLAB and Python code to replicate the results can be found at: https://github.com/pablonuneznovo/tACS_Robinson

## Notes

https://github.com/pablonuneznovo/tACS_Robinson

### Competing Interest Statement

The authors have declared no competing interest.

## References

1. Steriade M, Nuñez A, and Amzica F. A novel slow (¡1 Hz) oscillation of neocortical neurons in vivo: Depolarizing and hyperpolarizing components. Journal of Neuroscience 1993; 13:3252–65. doi:10.1523/jneurosci.13-08-03252.1993

2. Schiff ND. Central thalamic contributions to arousal regulation and neurological disorders of consciousness. Annals of the New York Academy of Sciences 2008; 1129:105–18. doi:10.1196/annals.1417.029

3. Forgacs PB, Frey HP, Velazquez A, Thompson S, Brodie D, Moitra V, Rabani L, Park S, Agarwal S, Falo MC, Schiff ND, and Claassen J. Dynamic regimes of neocortical activity linked to corticothalamic integrity correlate with outcomes in acute anoxic brain injury after cardiac arrest. Annals of Clinical and Translational Neurology 2017; 4:119–29. doi:10.1002/acn3.385

4. Hughes SW and Crunelli V. Thalamic mechanisms of EEG alpha rhythms and their pathological implications. Neuroscientist 2005; 11:357–72. doi:10.1177/1073858405277450

5. Schiff ND, Nauvel T, and Victor JD. Large-scale brain dynamics in disorders of consciousness. Current Opinion in Neurobiology 2014 Apr; 25:7–14. doi:10.1016/j.conb.2013.10.007.Available from: 10.1016/j.conb.2013.10.007%20https://linkinghub.elsevier.com/retrieve/pii/S0959438813002067

6. Chennu S, Finoia P, Kamau E, Allanson J, Williams GB, Monti MM, Noreika V, Arnatke-viciute A, Canales-Johnson A, Olivares F, Cabezas-Soto D, Menon DK, Pickard JD, Owen AM, and Bekinschtein TA. Spectral Signatures of Reorganised Brain Networks in Disorders of Consciousness. PLoS Computational Biology 2014; 10. doi:10.1371/journal.pcbi.1003887

7. Sitt JD, King JR, El Karoui I, Rohaut B, Faugeras F, Gramfort A, Cohen L, Sigman M, Dehaene S, and Naccache L. Large scale screening of neural signatures of consciousness in patients in a vegetative or minimally conscious state. Brain 2014; 137:2258–70. doi:10.1093/brain/awu141

8. Schiff ND. Recovery of consciousness after brain injury: a mesocircuit hypothesis. Trends in Neurosciences 2010 Jan; 33:1–9. doi:10.1016/j.tins.2009.11.002. Available from: https://linkinghub.elsevier.com/retrieve/pii/S0166223609001866

9. De Koninck BP, Brazeau D, Deshaies AA, Briand MM, Maschke C, Williams V, Arbour C, Williamson D, Duclos C, Bernard F, Blain-Moraes S, and De Beaumont L. Modulation of brain activity in brain-injured patients with a disorder of consciousness in intensive care with repeated 10-Hz transcranial alternating current stimulation (tACS): a randomised controlled trial protocol. BMJ Open 2024; 14. doi:10.1136/bmjopen-2023-078281

10. Barra A, Rosenfelder M, Mortaheb S, Carrière M, Martens G, Bodien YG, Morales-Quezada L, Bender A, Laureys S, Thibaut A, and Fregni F. Transcranial Pulsed-Current Stimulation versus Transcranial Direct Current Stimulation in Patients with Disorders of Consciousness: A Pilot, Sham-Controlled Cross-Over Double-Blind Study. Brain Sciences 2022 Mar; 12:429. doi:10.3390/brainsci12040429. Available from: https://www.mdpi.com/2076-3425/12/4/429

11. Zaehle T, Rach S, and Herrmann CS. Transcranial Alternating Current Stimulation Enhances Individual Alpha Activity in Human EEG. PLoS ONE 2010; 5:1–7. doi:10.1371/journal.pone.0013766

12. Vossen A, Gross J, and Thut G. Alpha power increase after transcranial alternating current stimulation at alpha frequency (a-tACS) reflects plastic changes rather than entrainment. Brain Stimulation 2015; 8:499–508. doi:10.1016/j.brs.2014.12.004

13. De Koninck BP, Brazeau D, Guay S, Herrero Babiloni A, and De Beaumont L. Transcranial Alternating Current Stimulation to Modulate Alpha Activity: A Systematic Review. Neuromodulation: Technology at the Neural Interface 2023 Dec; 26:1549–84. doi:10.1016/j.neurom.2022.12.007. Available from: 10.1016/j.neurom.2022.12.007%20https://linkinghub.elsevier.com/retrieve/pii/S1094715922014076

14. Agboada D, Zhao Z, and Wischnewski M. Neuroplastic effects of transcranial alternating current stimulation (tACS): from mechanisms to clinical trials. Frontiers in Human Neuroscience 2025; 19:1–13. doi:10.3389/fnhum.2025.1548478

15. Edlow BL, Claassen J, Schiff ND, and Greer DM. Recovery from disorders of consciousness: mechanisms, prognosis and emerging therapies. Nature Reviews Neurology 2021 Mar; 17:135–56. doi:10.1038/s41582-020-00428-x. Available from: 10.1038/s41582-020-00428-x%20https://www.nature.com/articles/s41582-020-00428-x

16. Zhang H, Ge Q, Liu X, Dang Y, Xu L, Zhuang Y, Wu S, Laureys S, He J, and Yu S. A shared central thalamus mechanism underlying diverse recoveries in disorders of consciousness. Nature Communications 2025; 16:1–19. doi:10.1038/s41467-025-65360-4

17. Robinson PA, Rennie CJ, and Wright JJ. Propagation and stability of waves of electrical activity in the cerebral cortex. Physical Review E - Statistical Physics, Plasmas, Fluids, and Related Interdisciplinary Topics 1997; 56:826–40. doi:10.1103/physreve.56.826

18. Robinson PA, Rennie CJ, Wright JJ, Bahramali H, Gordon E, and Rowe DL. Prediction of electroencephalographic spectra from neurophysiology. Physical Review E 2001 Jan; 63:021903. doi:10.1103/PhysRevE.63.021903. Available from: https://link.aps.org/doi/10.1103/PhysRevE.63.021903

19. Robinson PA, Rennie CJ, and Rowe DL. Dynamics of large-scale brain activity in normal arousal states and epileptic seizures. Physical Review E 2002 Apr; 65:041924. doi:10.1103/PhysRevE.65.041924. Available from: https://link.aps.org/doi/10.1103/PhysRevE.65.041924

20. Robinson P, Rennie C, Rowe D, and O’Connor S. Estimation of multiscale neurophysiologic parameters by electroencephalographic means. Human Brain Mapping 2004 Sep; 23:53–72. doi:10.1002/hbm.20032. Available from: https://onlinelibrary.wiley.com/doi/10.1002/hbm.20032

21. Cook BJ, Peterson ADH, Woldman W, and Terry JR. Neural Field Models: A mathematical overview and unifying framework. Mathematical Neuroscience and Applications 2022 Mar; Volume 2:1–67. doi:10.46298/mna.7284. arXiv: 2103.10554. Available from: https://mna.episciences.org/7284

22. Assadzadeh S, Annen J, Sanz L, Barra A, Bonin E, Thibaut A, Boly M, Laureys S, Gosseries O, and Robinson PA. Method for quantifying arousal and consciousness in healthy states and severe brain injury via EEG-based measures of corticothalamic physiology. Journal of Neuroscience Methods 2023; 398:109958. doi:10.1016/j.jneumeth.2023.109958. Available from: 10.1016/j.jneumeth.2023.109958

23. Cóngyǔ L, Tewarie P, Alnagger NLN, Mindlin I, Van der Lande GJM, Belloli L, Laureys S, Naccache L, Rohaut B, Thibaut A, Annen J, Gosseries O, Núñez P, and Sitt JD. Individualised electrophysiological neural field models for the assessment of thalamocortical function in disorders of consciousness: A multicentre study. PLOS Computational Biology 2026; 22:e1014905. doi:10.1371/journal.pcbi.1014905. Available from: https://dx.plos.org/10.1371/journal.pcbi.1014905

24. Tewarie PKB, Abeysuriya R, Panda R, Núñez P, Vitello MM, Lande G van der, Gosseries O, Thibaut A, Laureys S, Deco G, and Annen J. Individual trajectories for recovery of neocortical activity in disorders of consciousness. PLOS Computational Biology 2025 Nov; 21. Ed. by Taylor PN:e1013659. doi:10.1371/journal.pcbi.1013659. Available from: 10.1371/journal.pcbi.1013659%20https://dx.plos.org/10.1371/journal.pcbi.1013659

25. Fung PK and Robinson PA. Neural field theory of synaptic metaplasticity with applications to theta burst stimulation. Journal of Theoretical Biology 2014; 340:164–76. doi:10.1016/j.jtbi.2013.09.021. Available from: 10.1016/j.jtbi.2013.09.021

26. Wilson MT, Fung PK, Robinson PA, Shemmell J, and Reynolds JNJ. Calcium dependent plasticity applied to repetitive transcranial magnetic stimulation with a neural field model. Journal of Computational Neuroscience 2016 Aug; 41:107–25. doi:10.1007/s10827-016-0607-7. Available from: 10.1007/s10827-016-0607-7%20http://link.springer.com/10.1007/s10827-016-0607-7

27. Gramfort A, Luessi M, Larson E, Engemann DA, Strohmeier D, Brodbeck C, Goj R, Jas M, Brooks T, Parkkonen L, and Hämäläinen MS. MEG and EEG data analysis with MNE-Python. Frontiers in Neuroscience 2013; 7. doi:10.3389/fnins.2013.00267. Available from: http://journal.frontiersin.org/article/10.3389/fnins.2013.00267/abstract

28. Abeysuriya RG, Rennie CJ, and Robinson PA. Prediction and verification of nonlinear sleep spindle harmonic oscillations. Journal of Theoretical Biology 2014; 344:70–7. doi:10.1016/j.jtbi.2013.11.013. Available from: 10.1016/j.jtbi.2013.11.013

29. Rowe DL, Robinson PA, and Rennie CJ. Estimation of neurophysiological parameters from the waking EEG using a biophysical model of brain dynamics. Journal of Theoretical Biology 2004; 231:413–33. doi:10.1016/j.jtbi.2004.07.004

30. Gutenkunst RN, Waterfall JJ, Casey FP, Brown KS, Myers CR, and Sethna JP. Universally Sloppy Parameter Sensitivities in Systems Biology Models. PLoS Computational Biology 2007 Oct; 3. Ed. by Arkin AP:e189. doi:10.1371/journal.pcbi.0030189. Available from: https://dx.plos.org/10.1371/journal.pcbi.0030189

31. Abeysuriya R, Rennie C, and Robinson P. Physiologically based arousal state estimation and dynamics. Journal of Neuroscience Methods 2015 Sep; 253:55–69. doi: 10.1016/j.jneumeth.2015.06.002. Available from: 10.1016/j.jneumeth.201506002%20https://linkinghub.elsevier.com/retrieve/pii/S0165027015002198

32. Abeysuriya R and Robinson P. Real-time automated EEG tracking of brain states using neural field theory. Journal of Neuroscience Methods 2016 Jan; 258:28–45. doi: 10.1016/j.jneumeth.2015.09.026. Available from: 10.1016/j.jneumeth.2015.09.026%20https://linkinghub.elsevier.com/retrieve/pii/S0165027015003593

33. Virtanen P et al. SciPy 1.0: fundamental algorithms for scientific computing in Python. Nature Methods 2020 Mar; 17:261–72. doi: 10.1038/s41592-019-0686-2. Available from: https://www.nature.com/articles/s41592-019-0686-2

34. Seabold S and Perktold J. Statsmodels: Econometric and Statistical Modeling with Python. 2010 :92–6. doi: 10.25080/Majora-92bf1922-011. Available from: https://doi.curvenote.com/10.25080/Majora-92bf1922-011

35. Bakdash JZ and Marusich LR. Repeated measures correlation. Frontiers in Psychology 2017; 8:1–13. doi: 10.3389/fpsyg.2017.00456

36. Vallat R. Pingouin: statistics in Python. Journal of Open Source Software 2018 Nov; 3:1026. doi: 10.21105/joss.01026

37. Carhart-Harris RL, Leech R, Hellyer PJ, Shanahan M, Feilding A, Tagliazucchi E, Chialvo DR, and Nutt D. The entropic brain: A theory of conscious states informed by neuroimaging research with psychedelic drugs. Frontiers in Human Neuroscience 2014; 8:1–22. doi: 10.3389/fnhum.2014.00020

38. Rocha RP, Koçillari L, Suweis S, De Filippo De Grazia M, Schotten MT de, Zorzi M, and Corbetta M. Recovery of neural dynamics criticality in personalized whole-brain models of stroke. Nature Communications 2022; 13. doi: 10.1038/s41467-022-30892-6

39. Alnagger NL, Cardone P, Martial C, Perl YS, Mindlin I, Sitt JD, Roseman L, Carhart-Harris R, Nutt D, Mallaroni P, Mason N, Ramaekers JG, Bonhomme V, Laureys S, Deco G, Gosseries O, Núñez P, and Annen J. A Virtual Clinical Trial of Psychedelics to Treat Patients With Disorders of Consciousness. Advanced Science 2025; 11780:1–17. doi: 10.1002/advs.202511780

40. Tavakoli AV and Yun K. Transcranial alternating current stimulation (tACS) mechanisms and protocols. Frontiers in Cellular Neuroscience 2017; 11:1–10. doi: 10.3389/fncel.2017.00214

41. Antal A and Herrmann CS. Transcranial Alternating Current and Random Noise Stimulation: Possible Mechanisms. Neural Plasticity 2016; 2016. doi: 10.1155/2016/3616807

42. Bienenstock EL, Cooper LN, and Munro PW. Theory for the development of neuron selectivity: orientation specificity and binocular interaction in visual cortex. The Journal of neuroscience 1982; 2:32–48. doi: 10.1523/jneurosci.02-01-00032.1982

43. Xia M, Wang J, and He Y. BrainNet Viewer: A Network Visualization Tool for Human Brain Connectomics. PLoS ONE 2013; 8. doi: 10.1371/journal.pone.0068910

