## Supplementary Information for "Delayed changes in model-derived corticothalamic parameters after a 10-Hz tACS protocol in disorders of consciousness: an exploratory longitudinal neural field modelling study"


#### 1 Corticothalamic neural field model

The cortico-thalamic neural mass model represents the large-scale dynamics of four interconnected neuronal populations: cortical excitatory ($e$), cortical inhibitory ($i$), thalamic relay ($s$), and thalamic reticular ($r$), coupled via synaptic gains (Figure 1). The model produces an analytical expression for the EEG power spectrum as a function of these gains and synaptic kinetic parameters [1, 2]. For each population $A$, the mean firing rate $Q_A$ is computed as the output of a nonlinear sigmoid function $Q_A = S(V_A)$ with the mean membrane potential $V_A$ as input:

$$S(V_A) = \frac{Q_{max}}{1 + e^{\frac{V_A - \theta}{\sigma}}} \tag{1}$$

The mean potential $V_A$ is obtained from the firing activity $\phi_B$ in other connected populations

$$D(t)V_A(r, t) = \sum_B \nu_{AB}\phi_B(r, t - \tau_{AB}) \tag{2}$$

$$D(t) = \frac{1}{\alpha\beta}\frac{d^2}{dt^2} + \left(\frac{1}{\alpha} + \frac{1}{\beta}\right)\frac{d}{dt} + 1 \tag{3}$$

where $V_A(r,t)$ is the mean membrane potential of population $A$ at position $r$ and time $t$, $\theta$ is the threshold that the potential requires to produce an action potential, $Q_{max}$ is the maximum of the sigmoid function (maximum firing rate), and $\sigma$ is the variance of the threshold. $\nu_{AB}$ is the synaptic connection to population $A$ from population $B$. $\phi_B(r, t - \tau_{AB})$ is the mean firing rate, with a time delay $\tau_{AB}$ equal to $t_0/2$ of the corticothalamic propagation time due to anatomical separation for the connections between cortical and thalamic populations. (i.e., only when $A$ and $B$ are cortical and thalamic populations respectively, otherwise it is equal to 0). $\alpha$ and $\beta$ are the decay and rise time of the response of the cell-body potential.

The spreading of the firing rate in a population towards other populations over white matter tracts obeys the damped wave equation:

$$\left(\frac{1}{\gamma_A^2}\frac{d^2}{dt^2} + \frac{2}{\gamma_A}\frac{d}{dt} + 1 - r_A^2\nabla^2\right)\phi_A(r,t) = Q_A \tag{4}$$

where $\gamma_A$ is the cortical damping rate and $r_A^2$ is the characteristic propagation range.

To obtain the analytical EEG spectrum, the model is transformed into the frequency domain. First, the spatially uniform steady state is obtained by setting the temporal and spatial derivatives in Eqs. 3 and 4 to zero. The activity is then approximated as a first-order perturbation around this steady state by linearizing the sigmoid input-output function:

$$Q_A(r,t) = Q_A^{(0)} + \rho_A\left[V_A(r,t) - V_A^{(0)}\right], \tag{5}$$

where

$$\rho_A = \left.\frac{dS(V_A)}{dV_A}\right|_{V_A = V_A^{(0)}}. \tag{6}$$

Applying a Fourier transform to the linearized equations yields the transfer function relating the cortical excitatory firing field $\phi_e(k,\omega)$ to the thalamic input $\phi_n(k,\omega)$, where $k$ is the wave vector and $\omega$ is the angular frequency:

$$\frac{\phi_e(k,\omega)}{\phi_n(k,\omega)} = \frac{G_{es}G_{sn}L^2 e^{i\omega t_0/2}}{(1 - G_{ei}L)(1 - G_{srs}L^2)\,(k^2 r_e^2 + q^2 r_e^2)}, \tag{7}$$

with

$$q^2 r_e^2 = \left(1 - \frac{i\omega}{\gamma_e}\right)^2 - \frac{L}{1 - G_{ei}L}\left[G_{ee} + \frac{(G_{ese} + G_{esre}L)L}{1 - G_{srs}L^2}e^{i\omega t_0}\right], \tag{8}$$

$$G_{AB} = \rho_A \nu_{AB}, \tag{9}$$

and

$$L = \left(1 - \frac{i\omega}{\alpha}\right)^{-1}\left(1 - \frac{i\omega}{\beta}\right)^{-1}. \tag{10}$$

Here, $G_{AB}$ denotes the differential response of population $A$ per unit input from population $B$. The loop gains are defined as $G_{ese} = G_{es}G_{se}$ for the excitatory corticothalamic loop, $G_{esre} = G_{es}G_{sr}G_{re}$ for the inhibitory corticothalamic loop through the relay and reticular populations, and $G_{srs} = G_{sr}G_{rs}$ for the intrathalamic loop.

The EEG power spectrum is then obtained by integrating the squared magnitude of the cortical excitatory field over wave vector $k$:

$$P(\omega) = \int \frac{d^2k}{(2\pi)^2}\,|\phi_e(k,\omega)|^2\,F(k), \tag{11}$$

where

$$F(k) = e^{-k^2/k_0^2} \tag{12}$$

is a spatial low-pass filter that accounts for volume conduction, reducing the contribution of high-spatial-frequency cortical modes. Following previous implementations, $k_0$ was fixed to $10 \text{ m}^{-1}$.

Finally, an EMG nuisance component is added to account for residual high-frequency muscle activity above 25 Hz:

$$P_{\text{total}}(\omega) = P(\omega) + P_{\text{EMG}}(\omega), \tag{13}$$

with

$$P_{\text{EMG}}(\omega) = A_{\text{EMG}} \frac{(\omega/2\pi f_{\text{EMG}})^2}{\left[1 + (\omega/2\pi f_{\text{EMG}})^2\right]^2}. \tag{14}$$

Steady-state linear synaptic gains between model populations can be reduced to a lower-dimensional parameter space [3, 4] composed of $S_{CC}$ (corresponding to $X$ in [5, 3]), $S_{CT}$ (corresponding to $Y$), and $S_{IT}$ (corresponding to $Z$), as also adopted in [4, 6], defined as follows:

$$S_{CC} = \frac{G_{ee}}{1 - G_{ei}} \quad \text{(intracortical loop gain)} \tag{15}$$

$$S_{CT} = \frac{G_{ese} + G_{esre}}{(1 - G_{srs})(1 - G_{ei})} \quad \text{(corticothalamic loop gain)} \tag{16}$$

$$S_{IT} = -G_{srs} \frac{\alpha\beta}{(\alpha + \beta)^2} \quad \text{(intrathalamic loop gain)} \tag{17}$$

### 2 Notable subject case studies

#### Active patient S07

This patient's etiology was traumatic brain injury (TBI). This patient started the protocol in an eMCS state in the first pre-tACS assessment, and their power spectrum showed a clear theta peak at 5 Hz, as well as a high-theta/low-alpha peak around 8 Hz. The power spectrum showed minimal variation over the course of the sessions, but the 8 Hz peak increased in strength, and in the case of the recording 7 days after the last session, width. Interestingly, this pattern does not match any of the canonical spectra of the “ABCD” functional preservation model [7]. Nonetheless, the presence of an alpha peak is a sign of increased likelihood of recovery in acute patients and indicates preserved corticothalamic integrity, in accordance to the the CRS-R assessment and the corticothalamic model parameters [7].

#### Sham patients S09 and S10

Patients S09 and S10, both with a traumatic brain injury (TBI) etiology, provide critical insight into the natural, spontaneous fluctuations typical of the DoC trajectory. Patient S09 started the protocol in an MCS- state, with a power spectrum displaying a low-alpha peak around 8 Hz and a slight high-delta/low-theta peak around 4 Hz. The 8 Hz peak fluctuated in strength over the sessions and increased notably 24 hours after the last session, pulling the $S_{CC} - S_{CT}$ parameter close to the 0.73 “consciousness” threshold. However, 7 days after the last session, the $S_{CC} - S_{CT}$ parameter regressed to a state similar to baseline. This lower $S_{CC} - S_{CT}$

value was accompanied by an increase in the high-frequency ($> 25$ Hz) EMG component in the model (also directly observable in the power spectral density). This increased pericranial muscle artifact serves as a physiological proxy for heightened arousal and motor tone [8].

Patient S10 displayed a similar spectral profile on day 1, with an 8 Hz peak and a small 4.5 Hz peak. The low-theta peak fluctuated over the pre-sham stimulation recordings, while the 8 Hz peak decreased until almost disappearing 24 hours after the last session, clinically accompanied by a drop to an MCS- assessment. Intriguingly, 7 days after the last session, the patient showed a spontaneous resurgence of the low-alpha peak, which was accompanied by a clinical return to an MCS+ status and an $S_{CC} - S_{CT}$ value drifting back towards the consciousness threshold.

Figure S5 shows the trajectories in model parameter space and power spectra of the case studies over the duration of the protocol and follow-up recordings.

### BCM plasticity-based model of transduction delays

We developed an illustrative simulation based on the BCM principles from [9, 10] to examine whether a delayed pattern resembling the observed changes in corticothalamic loop gain could arise within this framework. We represented $S_{CT}(t)$ phenomenologically as the baseline loop gain $S_{CT_0}$ plus a time-dependent change $w(t)$ governed by the modelled synaptic-strengthening dynamics:

$$S_{CT}(t) = S_{CT_0} + w(t) \tag{18}$$

In this simple model, we set the stimulation envelope $S(t)$ to drive the influx of intracellular calcium, $[\mathrm{Ca}^{2+}]$, up to a maximum stimulus-induced concentration $C_{max}$, which is governed by a time constant $\tau_{Ca}$:

$$\frac{d[\mathrm{Ca}^{2+}]}{dt} = \frac{C_{max}S(t) - [\mathrm{Ca}^{2+}]}{\tau_{ca}} \tag{19}$$

The calcium concentration then dictates the direction and magnitude of plasticity [10, 11]. To dynamically model this, the target function $\Omega([\mathrm{Ca}^{2+}])$ and learning rate $\eta([\mathrm{Ca}^{2+}])$ were explicitly defined using continuous dual-sigmoid functions $\sigma(c, \theta)$ governed by calcium depression ($\theta_d$) and potentiation ($\theta_p$) thresholds, with a transition slope $k$ [9, 10]:

$$\sigma(c, \theta) = \frac{1}{1 + \exp\left(-\frac{c-\theta}{k}\right)} \tag{20}$$

$$\Omega([\mathrm{Ca}^{2+}]) = 0.5 - 0.5\sigma([\mathrm{Ca}^{2+}], \theta_d) + 1.0\sigma([\mathrm{Ca}^{2+}], \theta_p) \tag{21}$$

$$\eta([\mathrm{Ca}^{2+}]) = \eta_0\sigma([\mathrm{Ca}^{2+}], \theta_d) \tag{22}$$

The “target strength” synaptic weight $\hat{w}_{ab}(t)$ between populations $a$ and $b$ is modeled as a simple protein cascade model by a differential equation modulated by its calcium-dependent target $\Omega([\mathrm{Ca}^{2+}]_a)$ and a plasticity rate $\eta([\mathrm{Ca}^{2+}])$ [9]:

$$\frac{d\hat{w}}{dt} = \eta([\mathrm{Ca}^{2+}])\left(w_{max}\Omega([\mathrm{Ca}^{2+}]) - \hat{w}\right) \tag{23}$$

where $w_{max}$ is the maximum synaptic weight. The transduction delay is modeled as:

$$\left(z\frac{d}{dt} + 1\right)^2 w = \hat{w} \tag{24}$$

where $z$ is the characteristic response timescale and $w$ is the actual synaptic weight between populations [9].

We assumed the same range of maximum synaptic weights ($w_{max}$) for both simulated groups. The difference between the modelled active and sham conditions was introduced through the calcium term ($C_{max}$). In the active condition, the stimulation-related calcium increase was assumed to be sufficient to engage the potentiation component of the model, whereas in the sham condition the calcium envelope was assumed to remain too small to produce appreciable plasticity.

The parameters of the coupled differential equations were constrained by previous modelling studies [9, 10] and the range of our empirical estimates. The initial loop gain ($S_{CT_0}$) was sampled between -0.15 and -0.05 to represent negative pre-intervention loop gains, and $w_{max}$ was sampled between 0.15 and 0.25 to illustrate changes on the scale of those observed in the active group.

The calcium dynamics and BCM thresholds followed the bidirectional plasticity model of Shouval et al. (2002), later adapted for neural fields by Fung and Robinson (2014) and Wilson et al. (2016) [11, 9, 10]. Specifically, the depression ($\theta_d$) and potentiation ($\theta_p$) thresholds were fixed at 0.15 $\mu$M and 0.50 $\mu$M, respectively [10]. The dual-sigmoid transition slope ($k$) was set to 0.01 [11]. In the simulation, $C_{max}$ was chosen above the potentiation threshold in the active condition (0.7–0.9 $\mu$M) and below the depression threshold in the sham condition (0.01–0.05 $\mu$M).

The characteristic transduction timescale ($z$) was sampled uniformly between 36 and 60 hours for each simulated trajectory. The timescale was motivated by biological processes associated with late-phase potentiation and the trafficking and stabilization of synaptic receptors [12, 13, 14, 15]. The equations were integrated over 14 days with eight simulated trajectories per condition. The stimulation input was represented by a simplified two-hour daily envelope over five days. With the selected parameters, the simulated active condition exhibited a delayed increase in $S_{CT}$, while the sham condition remained approximately at baseline (supplementary Figure S9). The simulation therefore demonstrates that a delay of this order is feasible within the model. However, this does not mean that BCM-like plasticity occurred in the patients.

### 3 Model of synaptic dynamics ($\alpha$ and $\beta$)

At the macroscopic scale, the parameters $\alpha$ and $\beta$ represent the decay and rise rates of the mean cell-body potential, respectively. In the Robinson neural field model (NFM), the synaptodendritic filtering of incoming pulse rates $\phi_B(t)$ into a postsynaptic potential $V_A(r, t)$ is governed by the differential operator $D(t)$:

$$D(t)V_A(r, t) = \sum_B \nu_{AB}\phi_B(r, t - \tau_{AB}), \qquad \text{where} \quad D(t) = \frac{1}{\alpha\beta}\frac{d^2}{dt^2} + \left(\frac{1}{\alpha} + \frac{1}{\beta}\right)\frac{d}{dt} + 1 \tag{25}$$

The corresponding impulse response (the macroscopic synaptic kernel) evaluated over the time delay $u = t - t'$ is [4]:

$$L(u) = \frac{\alpha\beta}{\beta - \alpha}\left(e^{-\alpha u} - e^{-\beta u}\right), \qquad u \geq 0 \tag{26}$$

While $\alpha$ and $\beta$ appear as single effective rate constants in these equations, biophysically, the macroscopic response kernel can be seen as a linear combination of diverse microscopic synaptic currents [16, 17]. The effective synaptic response $L_{\text{eff}}(u)$ of a population can be modeled as the weighted sum of the underlying receptor conductances (primarily fast AMPA and $\text{GABA}_\text{A}$, and slow NMDA and $GABA_B$) [17]:

$$L_{\text{eff}}(u) = \frac{1}{\sum w_i} \sum_i w_i \, L_i(u) \tag{27}$$

where $w_i$ is the synaptic weight (conductance) of receptor type $i$, and $L_i(u)$ represents its specific kinetic profile with intrinsic rates $(\alpha_i, \beta_i)$. Thus, the fitted macroscopic rates $\alpha$ and $\beta$ can be seen as dynamic, weighted averages of these relative receptor contributions.

One mechanism by which Hebbian STDP can be expressed postsynaptically is the insertion of GluA1-containing AMPA receptors [18, 19]. By evaluating the derivative of the macroscopic kernel at $u = 0$, we find that the initial slope of the postsynaptic response is directly proportional to the product of the rate constants:

$$\left. \frac{dL(u)}{du} \right|_{u=0} = \alpha\beta \tag{28}$$

For the proposed biophysical kernel $L_{\text{eff}}(u)$, this initial slope is the weighted average of the individual receptor slopes:

$$\left. \frac{dL_{\text{eff}}(u)}{du} \right|_{u=0} = \frac{\sum w_i \alpha_i \beta_i}{\sum w_i} \tag{29}$$

Because AMPA receptors possess fast channel-opening kinetics [17], an increase in the relative contribution of a fast synaptic component can increase the initial slope of the aggregate response. Within the simplified macroscopic kernel, and this is compatible with an increase in $\beta$ for a given $\alpha$. However, the same change in this slope could also arise from changes in other receptor contributions or effective network dynamics.

Previous studies have reported higher fitted $\beta$ values in DoC patients than in healthy awake participants [4]. The exploratory increase in $\beta$ observed in the active group therefore does not necessarily represent a shift towards a healthy baseline. The response-duration measure $(1/\alpha + 1/\beta)$ decreased more in the active group than the sham group (supplementary Figure S10). Compensatory changes in synaptic responsiveness following deafferentation are one possible interpretation [20, 21], although neither the fitted rates nor the response-duration measure can identify a specific cellular mechanism. A contribution from high-frequency activity, including muscle activity, cannot be excluded, particularly given the attenuation of the $\beta$ differences between groups when fitting up to 25 Hz (supplementary Figure S4).

More importantly, unlike $\alpha$, the synaptic rise rate $\beta$ did not significantly correlate with CRS-R scores. This functional dissociation could support its role as a compensatory neuroplastic mechanism: the tACS-driven increase in $\beta$ may provide the necessary AMPA-mediated hyperexcitability for signal propagation, but it remains a pathological deviation driven by network damage, rather than a direct index of behavioral consciousness.

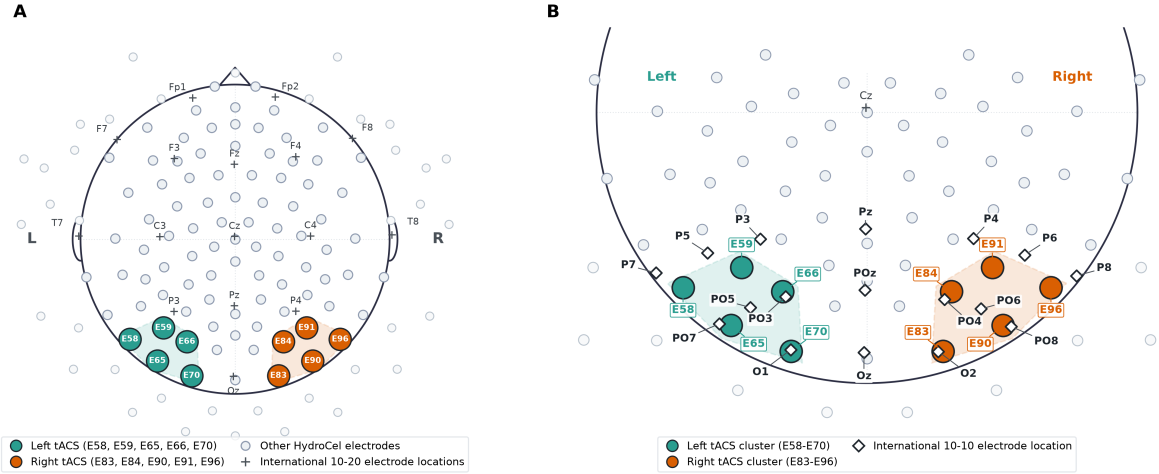



Figure S1: Bilateral parieto-occipital 10-Hz tACS stimulation montage on the 128-channel EGI HydroCel Geodesic Sensor Net and its correspondence with the International 10–10 system. **A:** Topographic map of all HydroCel electrodes (grey circles), with the left-hemisphere (teal: E58, E59, E65, E66, E70) and right-hemisphere (orange: E83, E84, E90, E91, E96) stimulation clusters shown alongside International 10–20 electrode locations (crosses). **B:** Posterior view comparing the ten stimulation electrodes against International 10–10 electrode locations (white diamonds), mapped by spherical alignment of 20 standard 10–20 electrode locations.

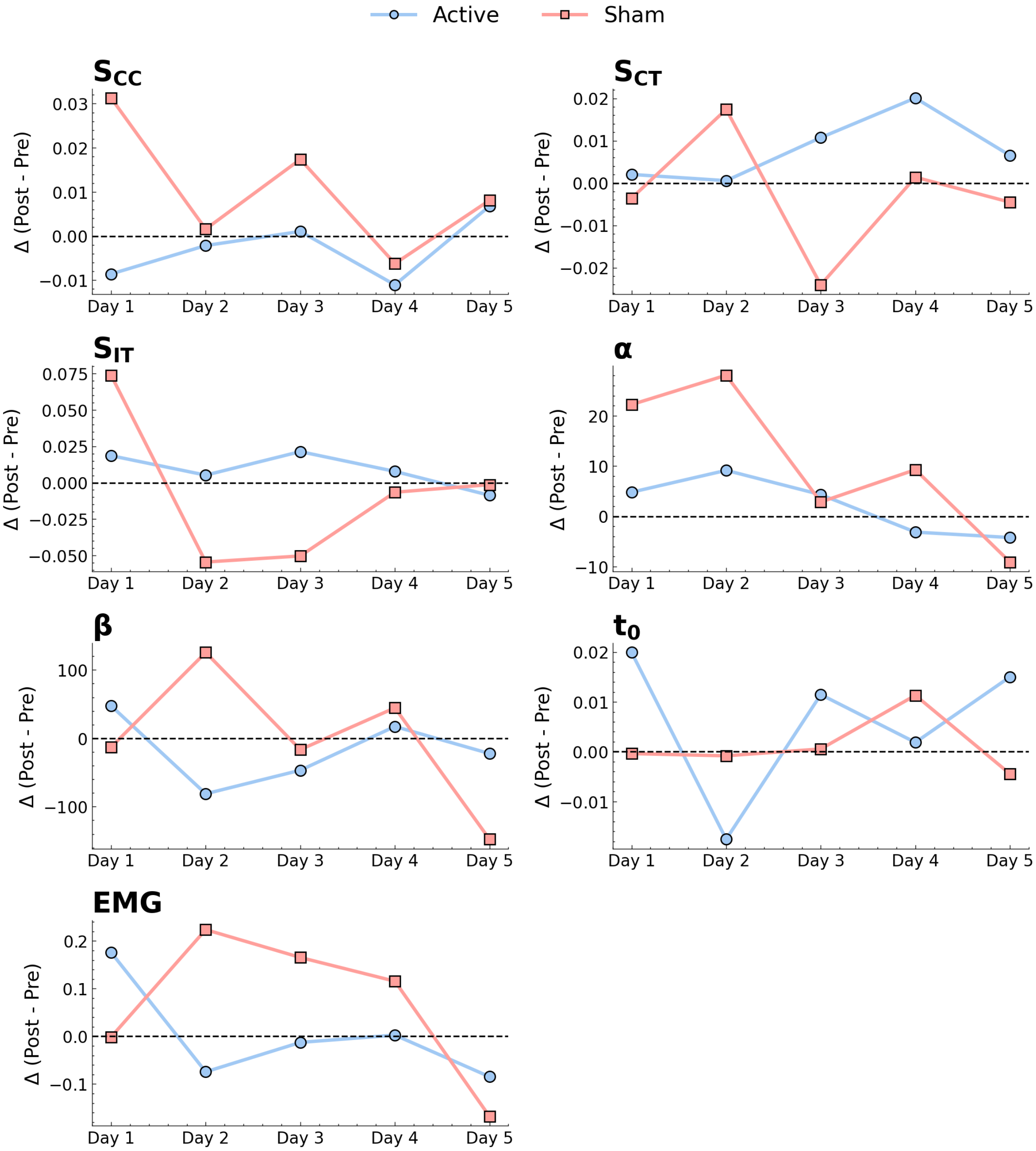


Figure S2: Mean within-session changes in the seven fitted model parameters during the five stimulation days. Each point represents the mean of the participant-level post-minus-pre changes on that day for the active tACS (blue circles) and sham (red squares) groups. The dashed line denotes zero change.

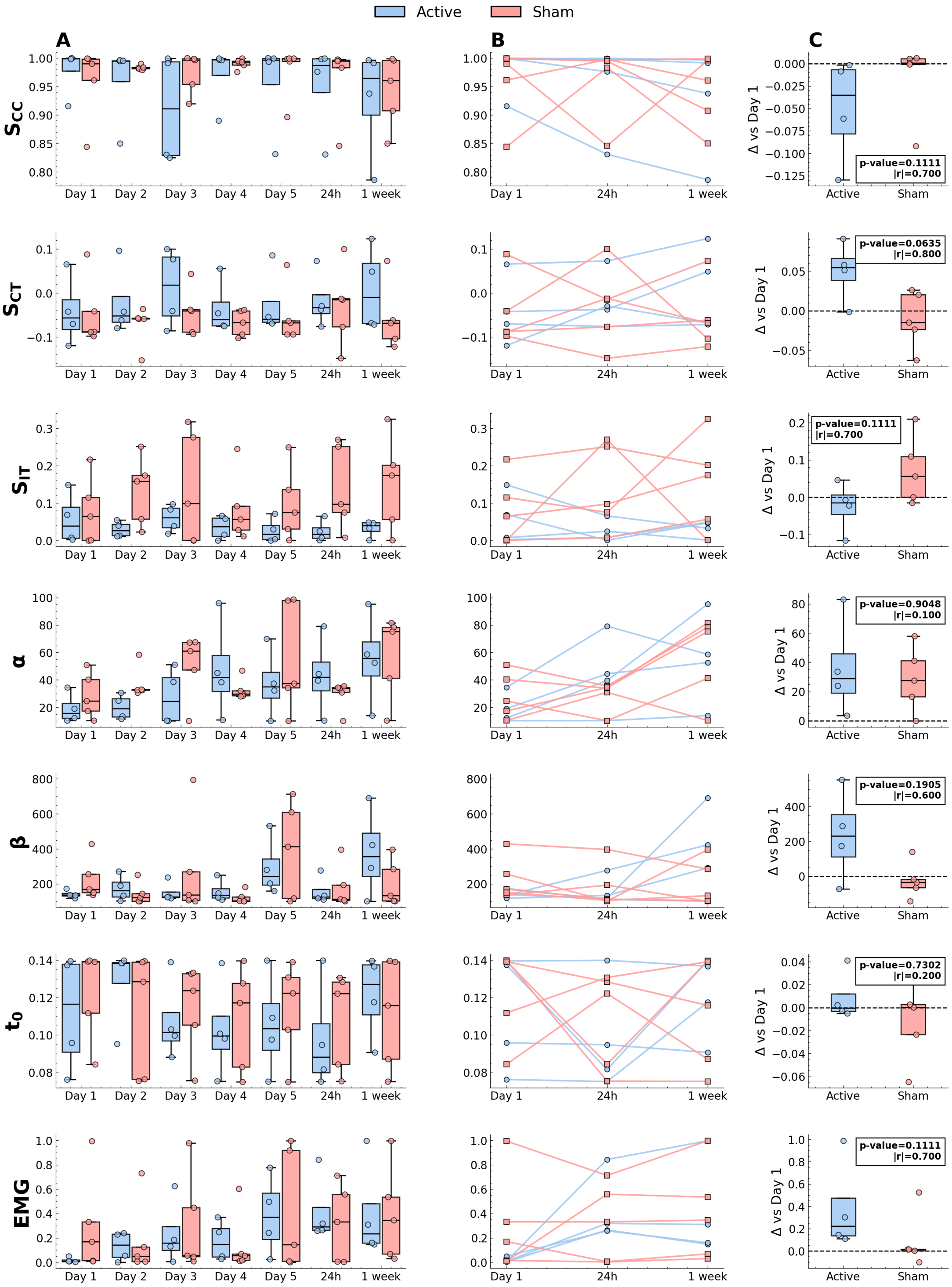


Figure S3: Longitudinal trajectories of the model parameters for patients with sTBI only (4 active, 5 sham): $S_{CC}$ (intracortical loop gain), $S_{CT}$ (corticothalamic loop gain), $S_{IT}$ (intrathalamic loop gain), $\alpha$ (decay rate of the cell-body potential), $\beta$ (rise rate of the cell-body potential), $t_0$ (corticothalamic delay, in seconds), and EMG. Blue: active tACS; red: sham. A: Boxplots of parameter estimates before stimulation on Days 1–5 and at the 24-hour and 1-week post-protocol follow-ups. B: Individual participant trajectories from Day 1 to the 24-hour and 1-week follow-ups. Circles and squares denote active and sham participants, respectively. C: Participant-level changes from Day 1 to the 1-week follow-up, with two-sided exact Mann–Whitney $U$ test $p$-values and absolute rank-biserial effect sizes.

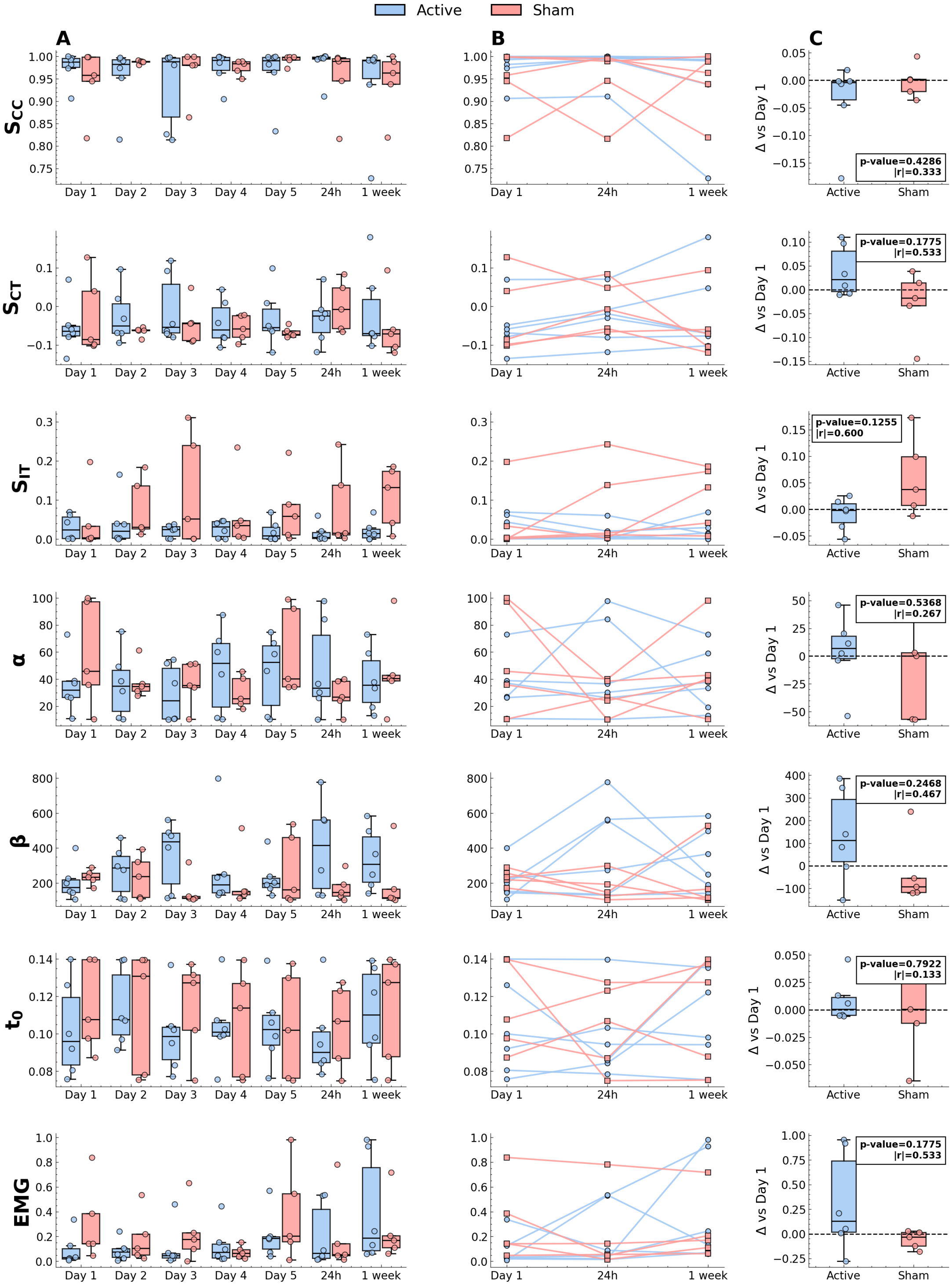


Figure S4: Longitudinal trajectories of the model parameters fitted over the 1–25 Hz frequency range: $S_{CC}$ (intracortical loop gain), $S_{CT}$ (corticothalamic loop gain), $S_{IT}$ (intrathalamic loop gain), $\alpha$ (decay rate of the cell-body potential), $\beta$ (rise rate of the cell-body potential), $t_0$ (corticothalamic delay, in seconds), and EMG. Blue: active tACS; red: sham. A: Boxplots of parameter estimates before stimulation on Days 1–5 and at the 24-hour and 1-week post-protocol follow-ups. B: Individual participant trajectories from Day 1 to the 24-hour and 1-week follow-ups. Circles and squares denote active and sham participants, respectively. C: Participant-level changes from Day 1 to the 1-week follow-up, with two-sided exact Mann–Whitney $U$ test $p$-values and absolute rank-biserial effect sizes.

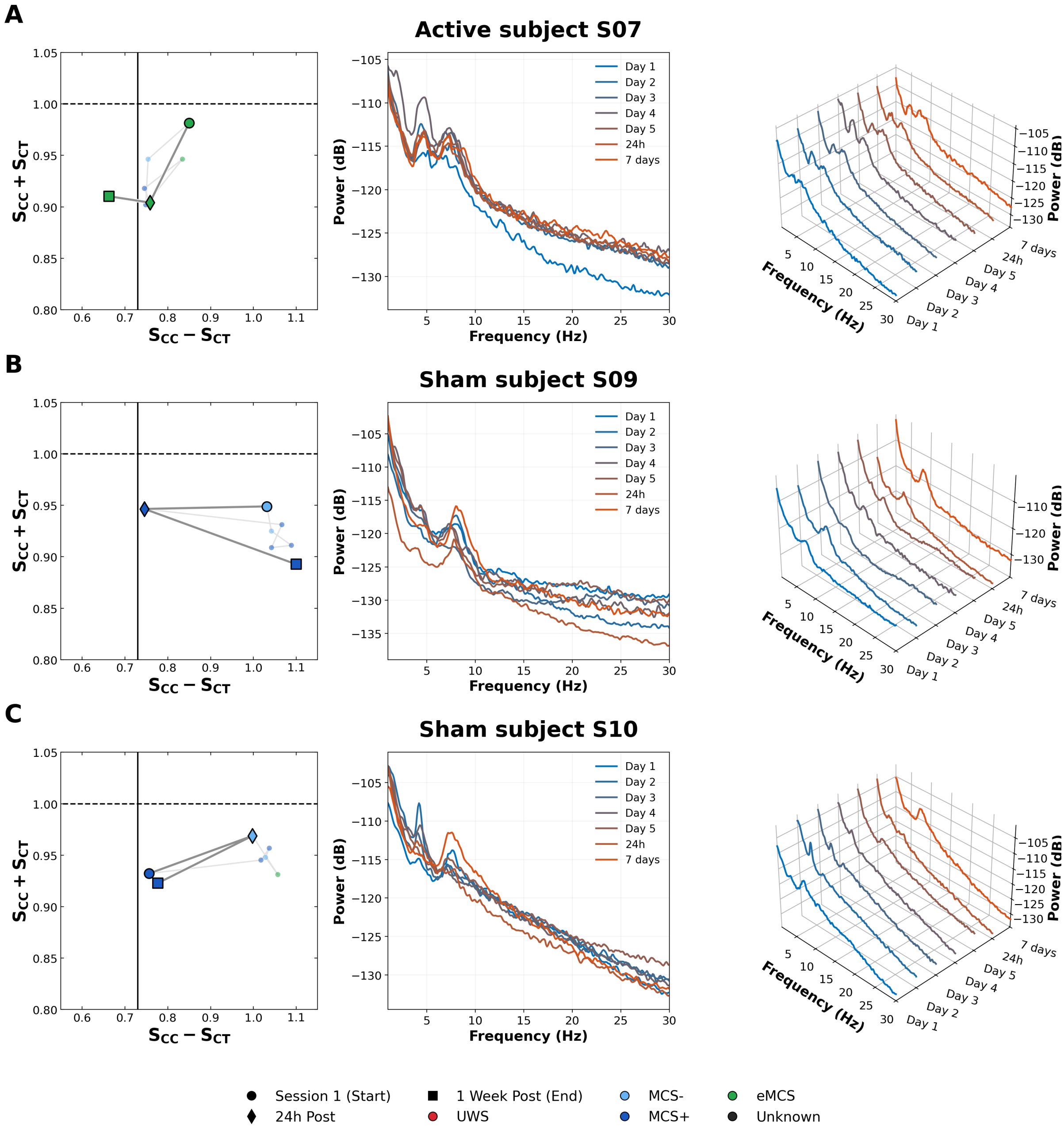



Figure S5: $S_{CC} - S_{CT}$ parameter trajectories and power spectral density over sessions for three notable case studies. A: Active subject S07. B: Sham subject S09. C: Sham subject S10. In the parameter trajectory plots, the initial, 24 hours after last session and 7 days after the last session points are represented by large opaque shapes, while the remaining points are represented by smaller semi-transparent shapes. For each subject, the first power spectrum plot show a 2D overlay of all the spectra across sessions (pre-tACS/sham), while the second shows a 3D view of the spectra, with the same color code as the 2D plot.

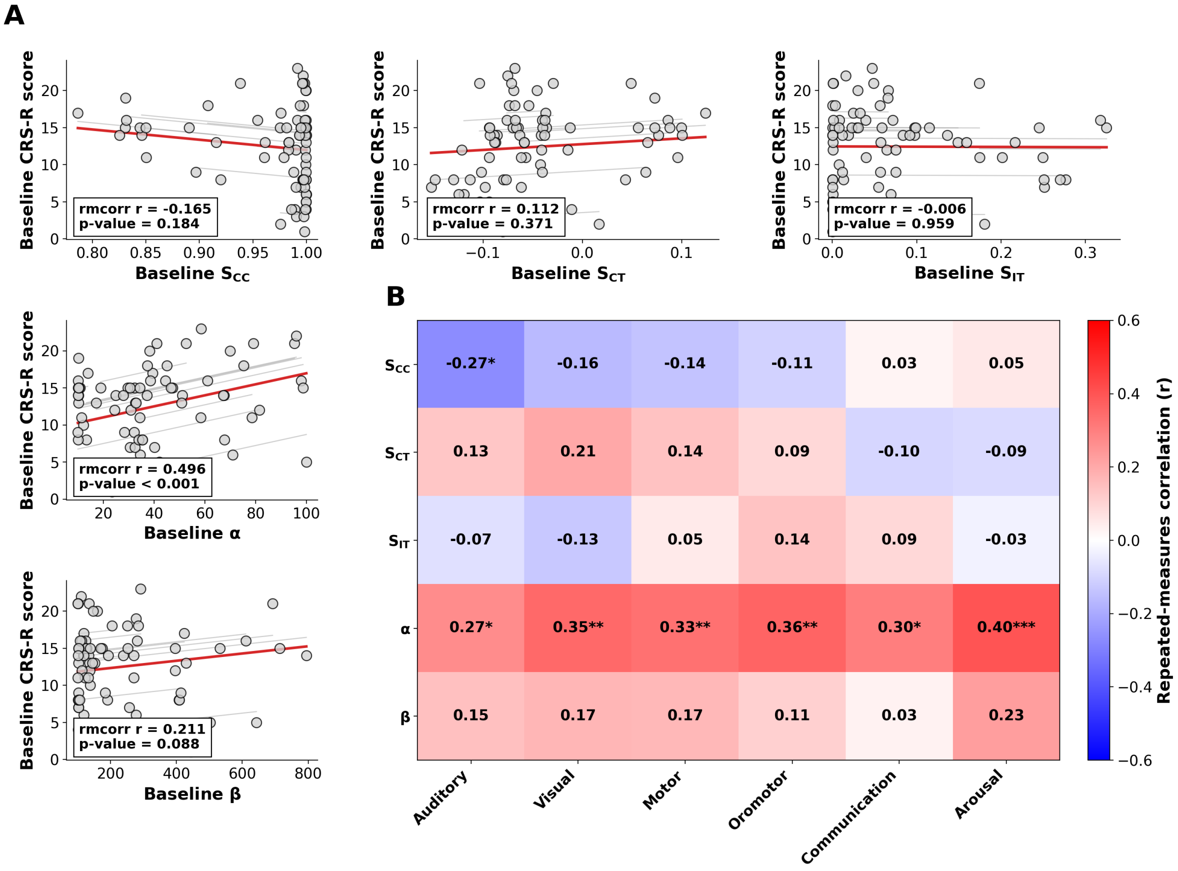


Figure S6: A: Repeated-measures correlations and uncorrected $p$-values between the $S_{CC}$, $S_{CT}$, $S_{IT}$, $\alpha$ and $\beta$ parameters and concurrent CRS-R total scores across the seven scheduled timepoints, without adjustment for session. Grey lines show participant-specific fits, and the red lines illustrate the common within-participant slope. B: Repeated-measures correlations between the model parameters and the six CRS-R subscales, without adjustment for session. Participant identity was accounted for in both panels. $^{*}p < 0.05$, $^{**}p < 0.01$, $^{***}p < 0.001$.

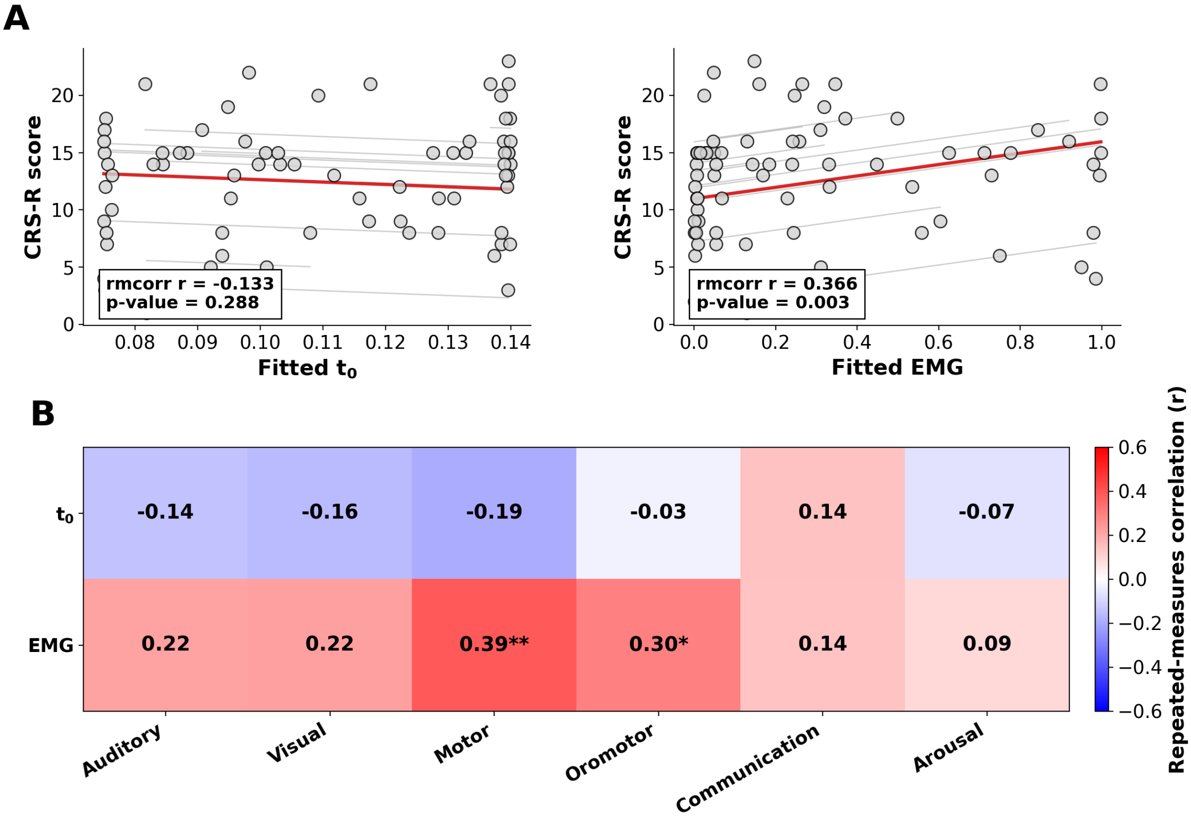


Figure S7: A: Repeated-measures correlations and uncorrected $p$-values between $t_0$ and the EMG parameter and concurrent CRS-R total scores across the seven scheduled timepoints, without adjustment for session. Grey lines show participant-specific fits, and the red lines illustrate the common within-participant slope. B: Repeated-measures correlations of $t_0$ and the EMG parameter with the six CRS-R subscales, without adjustment for session. Participant identity was accounted for in both panels. $^{*}p < 0.05$, $^{**}p < 0.01$, $^{***}p < 0.001$.

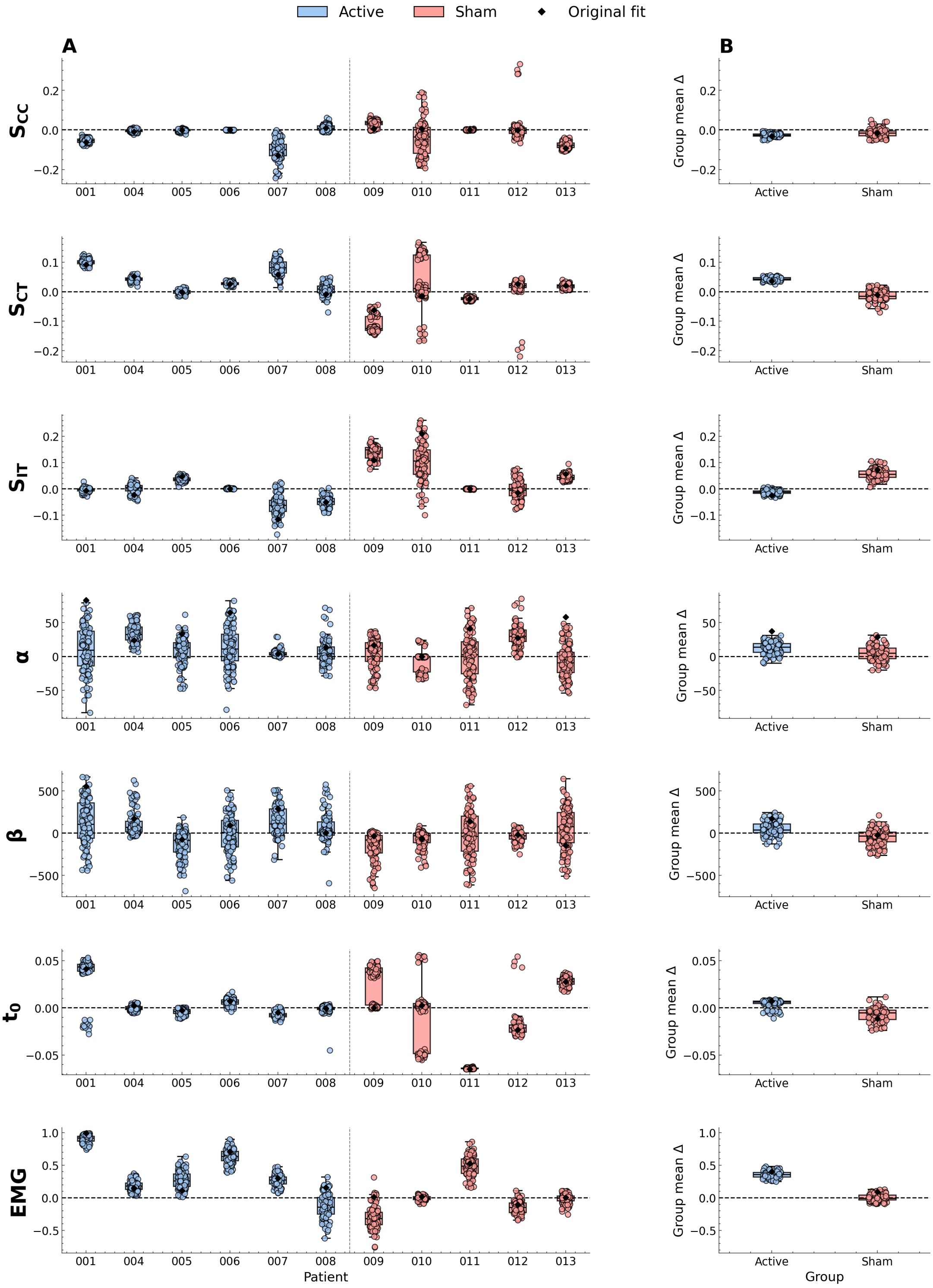


Figure S8: Numerical stability of changes in the seven fitted model parameters between Day 1 and the 1-week follow-up, based on 100 refits of each recording. Blue: active tACS; red: sham. A: Distributions of the 100 repeated-fit changes for each participant. B: Distributions of the 100 group mean changes, calculated by averaging the participant-level changes within each group for each repeat index. Black diamonds represent the original participant-level changes (A) and the corresponding original group mean changes (B).

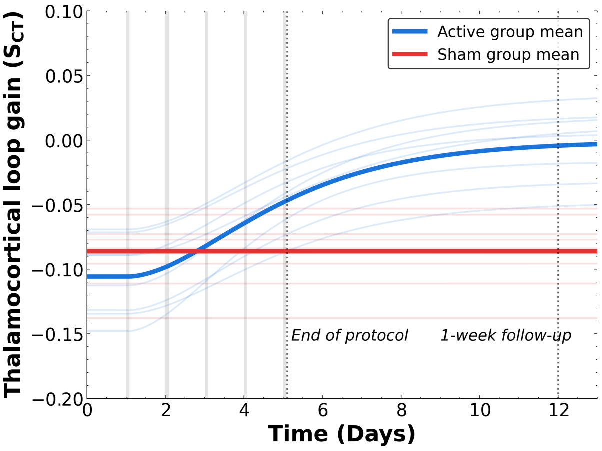


Figure S9: Simulation of BCM plasticity-mediated evolution of the corticothalamic loop gain $S_{CT}$ in the active (blue) and sham (red) groups. The initial random values of $S_{CT}$ were sampled from the range of the empirical observations. Delayed synaptic strengthening is driven by the tACS-mediated influx of $Ca^{2+}$.

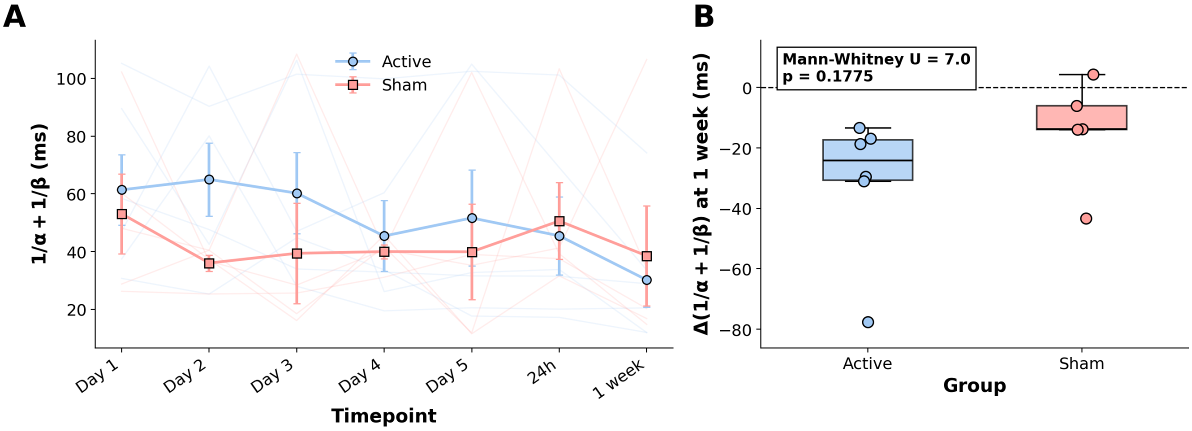


Figure S10: Long-term changes in the fitted macroscopic response duration. A: Group mean trajectories of the response-duration $(1/\alpha + 1/\beta)$ across the protocol, computed from the fitted $\alpha$ and $\beta$ parameters before each session and at follow-up. Thin lines show individual participants and markers show group mean $\pm$ standard error of the mean. B: One-week change in $(1/\alpha + 1/\beta)$ relative to Day 1 baseline for active and sham stimulation. Negative values indicate a shorter overall response duration. Group differences were assessed by means of a Mann-Whitney $U$ test.

Table T1: CRS-R scores across sessions and follow-up assessments.

| Case | Session | Days since injury | Timepoint | Auditory | Visual | Motor | Oromotor/verbal | Communication | Arousal | Total | Category |
|---|---|---|---|---|---|---|---|---|---|---|---|
| 1 | 1 | 26 | pre | 3 | 4 | 0 | 1 | 0 | 2 | 10 | MCS+ |
| | | | post | 0 | 1 | 2 | 0 | 0 | 1 | 4 | UWS |
| | 2 | 27 | pre | 3 | 1 | 2 | 0 | 0 | 1 | 7 | MCS+ |
| | | | post | | | | | | 0 | 0 | UWS |
| | 3 | 28 | pre | 3 | 4 | 5 | 1 | 0 | 2 | 15 | MCS+ |
| | | | post | 0 | 4 | 5 | 1 | 0 | 2 | 12 | MCS- |
| | 4 | 29 | pre | 4 | 5 | 5 | 1 | 1 | 2 | 18 | MCS+ |
| | | | post | 3 | 5 | 5 | 1 | 0 | 1 | 15 | MCS+ |
| | 5 | 30 | pre | 2 | 4 | 5 | 2 | 0 | 2 | 15 | MCS- |
| | | | post | 3 | 5 | 5 | 1 | 0 | 1 | 15 | MCS- |
| | 6 | 31 | post-protocol | 4 | 4 | 5 | 2 | 0 | 2 | 17 | MCS+ |
| | 7 | 36 | post 1 week | 3 | 5 | 6 | 3 | 1 | 3 | 21 | eMCS |
| 4 | 1 | 7 | pre | 1 | 1 | 2 | 1 | 0 | 1 | 6 | UWS |
| | | | post | 1 | 1 | 2 | 1 | 0 | 2 | 7 | UWS |
| | 2 | 8 | pre | 2 | 2 | 2 | 0 | 0 | 2 | 8 | MCS- |
| | | | post | 1 | 1 | 5 | 1 | 0 | 2 | 10 | MCS- |
| | 3 | 9 | pre | 3 | 3 | 5 | 1 | 1 | 1 | 14 | MCS+ |
| | | | post | 3 | 2 | 3 | 1 | 0 | 1 | 10 | MCS+ |
| | 4 | 10 | pre | 4 | 5 | 6 | 3 | 1 | 3 | 22 | eMCS |
| | | | post | 4 | 5 | 6 | 3 | 1 | 3 | 22 | eMCS |
| | 5 | 11 | pre | 3 | 4 | 6 | 3 | 1 | 3 | 20 | eMCS |
| | | | post | 3 | 4 | 5 | 3 | 1 | 3 | 19 | MCS+ |
| | 6 | 12 | post-protocol | 4 | 4 | 6 | 3 | 1 | 3 | 21 | eMCS |
| | 7 | 18 | post 1 week | 4 | 5 | 6 | 3 | 2 | 3 | 23 | eMCS |
| 5 | 1 | 24 | pre | 3 | 3 | 5 | 1 | 0 | 3 | 15 | MCS+ |
| | | | post | 1 | 3 | 5 | 1 | 0 | 1 | 11 | MCS- |
| | 2 | 25 | pre | 3 | 4 | 5 | 1 | 0 | 1 | 14 | MCS+ |
| | | | post | 2 | 3 | 5 | 0 | 0 | 2 | 12 | MCS- |
| | 3 | 26 | pre | 3 | 4 | 5 | 1 | 0 | 3 | 16 | MCS+ |
| | | | post | 3 | 4 | 6 | 1 | 0 | 3 | 17 | eMCS |
| | 4 | 27 | pre | 4 | 5 | 5 | 2 | 1 | 3 | 20 | MCS+ |
| | | | post | 3 | 3 | 5 | 2 | 2 | 3 | 18 | eMCS |
| | 5 | 28 | pre | 3 | 5 | 6 | 1 | 0 | 3 | 18 | eMCS |
| | | | post | 3 | 5 | 5 | 1 | 0 | 3 | 17 | MCS+ |
| | 6 | 29 | post-protocol | 2 | 4 | 5 | 1 | 1 | 3 | 16 | MCS+ |
| | 7 | 35 | post 1 week | 4 | 5 | 5 | 2 | 2 | 3 | 21 | eMCS |
| 6 | 1 | 17 | pre | 2 | 0 | 2 | 1 | 0 | 3 | 8 | UWS |
| | | | post | 1 | 0 | 2 | 1 | 0 | 3 | 7 | UWS |
| | 2 | 18 | pre | 0 | 0 | 1 | 1 | 0 | 3 | 5 | UWS |
| | | | post | | | | | | 1 | 1 | UWS |
| | 3 | 19 | pre | | | | | | 1 | 1 | UWS |
| | | | post | 0 | 0 | 2 | 1 | 0 | 1 | 4 | UWS |

Continued on next page

Table T1: CRS-R scores across sessions and follow-up assessments (continued).

| Case | Session | Days since injury | Timepoint | Auditory | Visual | Motor | Oromotor/verbal | Communication | Arousal | Total | Category |
|---|---|---|---|---|---|---|---|---|---|---|---|
| | 4 | 20 | pre | 0 | 0 | 2 | 1 | 0 | 1 | 4 | UWS |
| | | | post | 3 | 0 | 2 | 1 | 0 | 1 | 7 | MCS+ |
| | 5 | 21 | pre | 0 | 0 | 2 | 1 | 0 | 3 | 6 | UWS |
| | | | post | 3 | 0 | 2 | 1 | 0 | 1 | 7 | MCS+ |
| | 6 | 22 | post-protocol | 3 | 0 | 2 | 2 | 0 | 1 | 8 | MCS+ |
| | 7 | 28 | post 1 week | 1 | 0 | 1 | 1 | 0 | 2 | 5 | UWS |
| 7 | 1 | 23 | pre | 1 | 1 | 6 | 2 | 0 | 3 | 13 | eMCS |
| | | | post | 3 | 1 | 6 | 2 | 0 | 3 | 15 | eMCS |
| | 2 | 24 | pre | 1 | 4 | 5 | 1 | 0 | 0 | 11 | MCS- |
| | | | post | 3 | 4 | 5 | 2 | 1 | 3 | 18 | MCS+ |
| | 3 | 25 | pre | 3 | 3 | 5 | 2 | 0 | 1 | 14 | MCS+ |
| | | | post | 2 | 3 | 5 | 2 | 0 | 3 | 15 | MCS- |
| | 4 | 26 | pre | 2 | 4 | 6 | 2 | 0 | 1 | 15 | eMCS |
| | | | post | 3 | 4 | 5 | 2 | 0 | 1 | 15 | MCS+ |
| | 5 | 27 | pre | 4 | 4 | 5 | 2 | 0 | 1 | 16 | MCS+ |
| | | | post | 2 | 4 | 5 | 2 | 0 | 1 | 14 | MCS- |
| | 6 | 28 | post-protocol | 3 | 4 | 6 | 2 | 1 | 3 | 19 | eMCS |
| | 7 | 34 | post 1 week | 3 | 4 | 6 | 2 | 0 | 2 | 17 | eMCS |
| 8 | 1 | 13 | pre | 0 | 0 | 2 | 1 | 0 | 1 | 4 | UWS |
| | | | post | 0 | 0 | 2 | 1 | 0 | 1 | 4 | UWS |
| | 2 | 14 | pre | 0 | 0 | 2 | 0 | 0 | 0 | 2 | UWS |
| | | | post | 1 | 0 | 1 | 0 | 0 | 0 | 2 | UWS |
| | 3 | 15 | pre | 0 | 0 | 2 | 1 | 0 | 0 | 3 | UWS |
| | | | post | 0 | 0 | 0 | 0 | 0 | 1 | 1 | UWS |
| | 4 | 16 | pre | 0 | 0 | 1 | 1 | 0 | 1 | 3 | UWS |
| | | | post | 0 | 0 | 1 | 1 | 0 | 1 | 3 | UWS |
| | 5 | 17 | pre | | | | | | | | |
| | | | post | | | | | | | | |
| | 6 | 18 | post-protocol | 0 | 1 | 1 | 1 | 0 | 1 | 4 | UWS |
| | 7 | 24 | post 1 week | 0 | 1 | 1 | 1 | 0 | 1 | 4 | UWS |
| 9 | 1 | 20 | pre | 2 | 3 | 5 | 1 | 0 | 1 | 12 | MCS- |
| | | | post | | | | | | 0 | 0 | UWS |
| | 2 | 21 | pre | 2 | 4 | 5 | 1 | 0 | 1 | 13 | MCS- |
| | | | post | 2 | 4 | 5 | 1 | 0 | 3 | 15 | MCS- |
| | 3 | 22 | pre | 3 | 4 | 5 | 0 | 0 | 2 | 14 | MCS+ |
| | | | post | 2 | 4 | 5 | 1 | 0 | 2 | 14 | MCS- |
| | 4 | 23 | pre | 3 | 4 | 5 | 1 | 0 | 2 | 15 | MCS+ |
| | | | post | 3 | 4 | 5 | 1 | 0 | 2 | 15 | MCS+ |
| | 5 | 24 | pre | 4 | 4 | 5 | 1 | 0 | 2 | 16 | MCS+ |
| | | | post | 2 | 4 | 5 | 1 | 0 | 2 | 14 | MCS- |
| | 6 | 25 | post-protocol | 3 | 4 | 5 | 1 | 0 | 1 | 14 | MCS+ |
| | 7 | 31 | post 1 week | 4 | 5 | 5 | 3 | 1 | 3 | 21 | MCS+ |

Continued on next page

Table T1: CRS-R scores across sessions and follow-up assessments (continued).

| Case | Session | Days since injury | Timepoint | Auditory | Visual | Motor | Oromotor/verbal | Communication | Arousal | Total | Category |
|---|---|---|---|---|---|---|---|---|---|---|---|
| 10 | 1 | 16 | pre | 3 | 3 | 5 | 2 | 0 | 2 | 15 | MCS+ |
| | | | post | 1 | 3 | 5 | 2 | 0 | 1 | 12 | MCS- |
| | 2 | 17 | pre | 3 | 3 | 5 | 2 | 0 | 2 | 15 | MCS+ |
| | | | post | 3 | 3 | 5 | 2 | 0 | 2 | 15 | MCS+ |
| | 3 | 18 | pre | 3 | 3 | 5 | 2 | 0 | 2 | 15 | MCS+ |
| | | | post | 3 | 3 | 5 | 1 | 0 | 1 | 13 | MCS+ |
| | 4 | 19 | pre | 1 | 3 | 2 | 2 | 0 | 1 | 9 | MCS- |
| | | | post | 0 | 3 | 3 | 2 | 0 | 1 | 9 | MCS- |
| | 5 | 20 | pre | 0 | 3 | 5 | 2 | 2 | 2 | 14 | eMCS |
| | | | post | 1 | 3 | 5 | 3 | 0 | 2 | 14 | MCS+ |
| | 6 | 21 | post-protocol | 1 | 3 | 5 | 2 | 0 | 1 | 12 | MCS- |
| | 7 | 27 | post 1 week | 3 | 3 | 5 | 3 | 0 | 1 | 15 | MCS+ |
| 11 | 1 | 26 | pre | 1 | 3 | 1 | 1 | 0 | 1 | 7 | MCS- |
| | | | post | | | | | | 0 | 0 | UWS |
| | 2 | 27 | pre | 1 | 1 | 2 | 1 | 0 | 2 | 7 | UWS |
| | | | post | 1 | 2 | 2 | 1 | 0 | 2 | 8 | MCS- |
| | 3 | 28 | pre | 1 | 3 | 2 | 1 | 0 | 1 | 8 | MCS- |
| | | | post | 1 | 1 | 1 | 1 | 0 | 1 | 5 | UWS |
| | 4 | 29 | pre | 2 | 3 | 2 | 1 | 0 | 1 | 9 | MCS- |
| | | | post | 2 | 3 | 2 | 1 | 0 | 1 | 9 | MCS- |
| | 5 | 30 | pre | 2 | 3 | 2 | 1 | 0 | 1 | 9 | MCS- |
| | | | post | 2 | 3 | 2 | 1 | 0 | 1 | 9 | MCS- |
| | 6 | 31 | post-protocol | 1 | 3 | 2 | 1 | 0 | 1 | 8 | MCS- |
| | 7 | 37 | post 1 week | 2 | 3 | 4 | 1 | 0 | 2 | 12 | MCS- |
| 12 | 1 | 23 | pre | 4 | 1 | 4 | 1 | 1 | 2 | 13 | MCS+ |
| | | | post | 4 | 1 | 2 | 1 | 1 | 1 | 10 | MCS+ |
| | 2 | 24 | pre | 3 | 3 | 2 | 1 | 1 | 1 | 11 | MCS+ |
| | | | post | 4 | 4 | 2 | 2 | 1 | 2 | 15 | MCS+ |
| | 3 | 25 | pre | 4 | 4 | 4 | 1 | 1 | 2 | 16 | MCS+ |
| | | | post | 3 | 1 | 2 | 1 | 0 | 1 | 8 | MCS+ |
| | 4 | 26 | pre | 4 | 4 | 4 | 1 | 1 | 1 | 15 | MCS+ |
| | | | post | 3 | 3 | 4 | 1 | 1 | 1 | 13 | MCS+ |
| | 5 | 27 | pre | 3 | 2 | 4 | 1 | 0 | 1 | 11 | MCS+ |
| | | | post | 3 | 5 | 4 | 1 | 0 | 1 | 14 | MCS+ |
| | 6 | 28 | post-protocol | 1 | 1 | 3 | 1 | 1 | 1 | 8 | MCS+ |
| | 7 | 34 | post 1 week | 3 | 3 | 2 | 1 | 0 | 2 | 11 | MCS+ |
| 13 | 1 | 19 | pre | 3 | 3 | 5 | 1 | 0 | 1 | 13 | MCS+ |
| | | | post | 2 | 3 | 5 | 1 | 0 | 1 | 12 | MCS- |
| | 2 | 20 | pre | 3 | 3 | 5 | 1 | 0 | 1 | 13 | MCS+ |
| | | | post | 2 | 3 | 5 | 1 | 0 | 1 | 12 | MCS- |
| | 3 | 21 | pre | 3 | 3 | 5 | 1 | 0 | 2 | 14 | MCS+ |
| | | | post | 2 | 3 | 5 | 1 | 0 | 1 | 12 | MCS- |

Continued on next page

Table T1: CRS-R scores across sessions and follow-up assessments (continued).

| Case | Session | Days since injury | Timepoint | Auditory | Visual | Motor | Oromotor/verbal | Communication | Arousal | Total | Category |
|---|---|---|---|---|---|---|---|---|---|---|---|
| | 4 | 22 | pre | 2 | 4 | 5 | 1 | 0 | 2 | 14 | MCS- |
| | | | post | 3 | 3 | 5 | 1 | 0 | 2 | 14 | MCS+ |
| | 5 | 23 | pre | 3 | 4 | 5 | 1 | 0 | 2 | 15 | MCS+ |
| | | | post | 3 | 4 | 5 | 1 | 0 | 2 | 15 | MCS+ |
| | 6 | 24 | post-protocol | 3 | 4 | 5 | 1 | 0 | 2 | 15 | MCS+ |
| | 7 | 30 | post 1 week | 4 | 4 | 5 | 2 | 1 | 2 | 18 | MCS+ |

Table T2: Between-group comparisons of signed changes in the model parameters from Day 1 (pre-stimulation) to the 24-hour and one-week follow-ups. Signed rank-biserial correlations ($r_{rb}$) are reported with percentile 95% confidence intervals (CI) from a participant-level bootstrap within each group (6 active, 5 sham), evaluated over all distinct resamples and weighted by their probabilities. Positive values indicate more positive changes in the active group. The $p$-values were obtained using two-sided exact Mann–Whitney $U$ tests.

| | 24 hours | | | 1 week | | |
|---|---|---|---|---|---|---|
| Parameter | $r_{rb}$ | 95% CI | $p$ | $r_{rb}$ | 95% CI | $p$ |
| $S_{CC}$ | −0.133 | [−0.867, 0.600] | 0.7922 | −0.333 | [−1.000, 0.400] | 0.4286 |
| $S_{CT}$ | 0.067 | [−0.733, 0.800] | 0.9307 | 0.733 | [0.200, 1.000] | 0.0519 |
| $S_{IT}$ | −0.667 | [−1.000, 0.000] | 0.0823 | −0.733 | [−1.000, −0.200] | 0.0519 |
| $\alpha$ | 0.667 | [0.067, 1.000] | 0.0823 | 0.133 | [−0.600, 0.800] | 0.7922 |
| $\beta$ | 0.467 | [−0.267, 1.000] | 0.2468 | 0.600 | [−0.067, 1.000] | 0.1255 |
| $t_0$ | 0.067 | [−0.667, 1.000] | 0.9307 | 0.200 | [−0.600, 0.867] | 0.6623 |
| EMG | 0.533 | [−0.133, 1.000] | 0.1775 | 0.733 | [0.200, 1.000] | 0.0519 |

#### References


1. Robinson PA, Rennie CJ, and Wright JJ. Propagation and stability of waves of electrical activity in the cerebral cortex. Physical Review E - Statistical Physics, Plasmas, Fluids, and Related Interdisciplinary Topics 1997; 56:826–40. DOI: 10.1103/physreve.56.826

2. Robinson PA, Rennie CJ, Wright JJ, Bahramali H, Gordon E, and Rowe DL. Prediction of electroencephalographic spectra from neurophysiology. Physical Review E 2001 Jan; 63:021903. DOI: 10.1103/PhysRevE.63.021903. Available from: https://link.aps.org/doi/10.1103/PhysRevE.63.021903

3. Abeysuriya R, Rennie C, and Robinson P. Physiologically based arousal state estimation and dynamics. Journal of Neuroscience Methods 2015 Sep; 253:55–69. DOI: 10.1016/j.jneumeth.2015.06.002. Available from: http://dx.doi.org/10.1016/j.jneumeth.2015.06.002%20https://linkinghub.elsevier.com/retrieve/pii/S0165027015002198

4. Assadzadeh S, Annen J, Sanz L, Barra A, Bonin E, Thibaut A, Boly M, Laureys S, Gosseries O, and Robinson PA. Method for quantifying arousal and consciousness in healthy states and severe brain injury via EEG-based measures of corticothalamic physiology. Journal of Neuroscience Methods 2023; 398:109958. DOI: 10.1016/j.jneumeth.2023.109958. Available from: https://doi.org/10.1016/j.jneumeth.2023.109958

5. Robinson P, Rennie C, Rowe D, and O'Connor S. Estimation of multiscale neurophysiologic parameters by electroencephalographic means. Human Brain Mapping 2004 Sep; 23:53–72. DOI: 10.1002/hbm.20032. Available from: https://onlinelibrary.wiley.com/doi/10.1002/hbm.20032

6. Cóngyŭ L, Tewarie P, Alnagger NL, Mindlin I, Van der Lande GJ, Belloli L, Laureys S, Naccache L, Rohaut B, Thibaut A, Annen J, Gosseries O, Núñez P, and Sitt JD. Individualised electrophysiological neural field models for the assessment of thalamocortical function in disorders of consciousness: a multicentre study. 2025 Oct. DOI: 10.1101/2025.10.24.683919. Available from: http://biorxiv.org/lookup/doi/10.1101/2025.10.24.683919

7. Forgacs PB, Frey HP, Velazquez A, Thompson S, Brodie D, Moitra V, Rabani L, Park S, Agarwal S, Falo MC, Schiff ND, and Claassen J. Dynamic regimes of neocortical activity linked to corticothalamic integrity correlate with outcomes in acute anoxic brain injury after cardiac arrest. Annals of Clinical and Translational Neurology 2017; 4:119–29. DOI: 10.1002/acn3.385

8. Abeysuriya R and Robinson P. Real-time automated EEG tracking of brain states using neural field theory. Journal of Neuroscience Methods 2016 Jan; 258:28–45. DOI: 10.1016/j.jneumeth.2015.09.026. Available from: http://dx.doi.org/10.1016/j.jneumeth.2015.09.026%20https://linkinghub.elsevier.com/retrieve/pii/S0165027015003593

9. Fung PK and Robinson PA. Neural field theory of synaptic metaplasticity with applications to theta burst stimulation. Journal of Theoretical Biology 2014; 340:164–76. DOI: 10.1016/j.jtbi.2013.09.021. Available from: http://dx.doi.org/10.1016/j.jtbi.2013.09.021

10. Wilson MT, Fung PK, Robinson PA, Shemmell J, and Reynolds JNJ. Calcium dependent plasticity applied to repetitive transcranial magnetic stimulation with a neural field model. Journal of Computational Neuroscience 2016 Aug; 41:107–25. DOI: 10.1007/s10827-016-0607-7. Available from: http://dx.doi.org/10.1007/s10827-016-0607-7%20http://link.springer.com/10.1007/s10827-016-0607-7

11. Shouval HZ, Bear MF, and Cooper LN. A unified model of NMDA receptor-dependent bidirectional synaptic plasticity. Proceedings of the National Academy of Sciences of the United States of America 2002; 99:10831–6. DOI: 10.1073/pnas.152343099

12. Citri A and Malenka RC. Synaptic plasticity: Multiple forms, functions, and mechanisms. Neuropsychopharmacology 2008; 33:18–41. DOI: 10.1038/sj.npp.1301559

13. Naskar S, Wan H, and Kemenes G. PT305-CaMKII stabilizes a learning-induced increase in AMPA receptors for ongoing memory consolidation after classical conditioning. Nature Communications 2014; 5. DOI: 10.1038/ncomms4967

14. Shepherd JD and Huganir RL. The cell biology of synaptic plasticity: AMPA receptor trafficking. Annual Review of Cell and Developmental Biology 2007; 23:613–43. DOI: 10.1146/annurev.cellbio.23.090506.123516

15. Kessels HW and Malinow R. Synaptic AMPA Receptor Plasticity and Behavior. Neuron 2009; 61:340–50. DOI: 10.1016/j.neuron.2009.01.015. Available from: http://dx.doi.org/10.1016/j.neuron.2009.01.015

16. Deco G, Ponce-Alvarez A, Hagmann P, Romani GL, Mantini D, and Corbetta M. How Local Excitation-Inhibition Ratio Impacts the Whole Brain Dynamics. Journal of Neuroscience 2014 Jun; 34:7886–98. DOI: 10.1523/JNEUROSCI.5068-13.2014. Available from: https://www.jneurosci.org/lookup/doi/10.1523/JNEUROSCI.5068-13.2014

17. Destexhe A, Mainen ZF, Sejnowski TJ, et al. Kinetic models of synaptic transmission. Methods in neuronal modeling 1998; 2:1–25

18. Diering GH and Huganir RL. The AMPA Receptor Code of Synaptic Plasticity. Neuron 2018; 100:314–29. DOI: 10.1016/j.neuron.2018.10.018. Available from: https://doi.org/10.1016/j.neuron.2018.10.018

19. Malinow R and Malenka RC. AMPA receptor trafficking and synaptic plasticity. Annual Review of Neuroscience 2002; 25:103–26. DOI: 10.1146/annurev.neuro.25.112701.142758

20. Timofeev I, Grenier F, Bazhenov M, Sejnowski TJ, and Steriade M. Origin of slow cortical oscillations in deafferented cortical slabs. Cerebral Cortex 2000; 10:1185–99. DOI: 10.1093/cercor/10.12.1185

21. Gwak YS, Kim HK, Kim HY, and Leem JW. Bilateral hyperexcitability of thalamic VPL neurons following unilateral spinal injury in rats. Journal of Physiological Sciences 2010; 60:59–66. DOI: 10.1007/s12576-009-0066-2
